# Shared environment, direct contact and social behaviour differentially shape microbiome similarity between partners across body compartments

**DOI:** 10.64898/2026.11.27.769624

**Authors:** Marco Graziano, Davide Piazza, Alessandro Devigili, Lapo Doni, Aruzhan Kaisar, Clelia Gasparini, Emanuele Bosi, Marco Fondi, Maria Elena Martino

## Abstract

Animals acquire much of their microbiome horizontally, through direct contact with other individuals or from the environment they share. Yet these routes covary in nature, making their relative contributions difficult to disentangle. Here, we experimentally separate these routes using the guppy (*Poecilia reticulata*), a model with a well-established framework for behavioural tracking, by manipulating physical contact while controlling and directly sampling the shared environment. We housed animals under direct contact, shared water without contact, or in isolation, and profiled skin, gill, gonad, intestine and water across two host origins and their reciprocal crosses. Cohoused partners were more similar than matched random fish in skin, gill and gonad even without physical contact, indicating that shared environmental exposure alone was sufficient to drive convergence. The effects of direct contact were modest and largely restricted to internal tissues, particularly the gut. Behaviour was significantly associated with intestinal microbiome composition, and both the frequency and duration of interactions between partners tracked the abundance of the intestinal symbiont Cetobacterium. Microbiome resemblance between social partners can therefore arise without direct contact and does not, in itself, demonstrate contact-mediated transmission. Together, our findings reveal social microbiome assembly as a process driven primarily by shared environmental exposure and further shaped by tissue-specific host filtering and behavioural interactions.

---

Animals are often conceived and studied through their own molecular lens, putting their DNA, and its interaction with the outer environment, as the main code of their physiological state. Yet, in ecological terms, animals appear as hosts to far smaller organisms, from bacteria and archaea to viruses, carried wherever they go. For these microbes the arrangement is highly advantageous: the host efficiently and continuously disperses them into environments they could never reach on their own^1^. In return, the microbiome extends host metabolic capacities, shaping its development, survival, resistance to disease and even behaviour^2,3^. However, unlike the host genome, our microbial half is not inherited intact, but it is mostly reassembled in each generation through horizontal acquisition from the surrounding environment. Understanding the holobiont – the host and its associated microorganisms – therefore requires connecting processes within hosts to the pathways through which microbes reach them.

Horizontal acquisition can occur through direct host-to-host dispersal or through the shared environmental pool^4^. Social interactions are widely associated with microbiome composition and microbial sharing, with implications for host health and social evolution^5,6^. The rates at which these interactions occur can predict gut community composition in wild baboons independently of diet and kinship^7^. Social contact contributes to microbial diversity across chimpanzee generations^8^ and in humans microbial sharing increases with cohabitation^9–13^. However, direct contact and shared environmental exposure often covary in nature, making their contributions difficult to disentangle. Interacting individuals also share space, and seed the same environmental reservoirs: homes, for example, are rapidly colonised by their occupants and re-seeded within days of moving in^14^. Microbiome similarity between social partners thus cannot, by itself, distinguish direct transfer from parallel acquisition from a shared reservoir. High-resolution tracking in wild mice identified distinct signals of the two routes^15^: socially associated bacteria were predominantly anaerobic, whereas space-associated taxa were more often aerotolerant and spore-forming. A similar association was also found in baboons^7^. These observations suggest that microbial traits may influence exchange routes, but separating contact from shared exposure remains a central experimental challenge^16,17^. Experiments that hold the environment constant come mainly from insects, in which some gut symbionts require contact with nestmates for transmission, while others are acquired from the hive^18,19^, and from captive vertebrates sharing the same environment^20^. Moreover, most studies have focused exclusively on the gut, despite evidence that body site is a predominant driver of microbiome^21^. If sharing a common environment is sufficient to drive microbial convergence, partners prevented from making physical contact should still resemble each other. Conversely, if host anatomy mediates the filtering of incoming microbes, the relative contributions of environmental and host-associated sources should differ between external and internal body compartments.

We addressed this challenge using the guppy (*Poecilia reticulata*). In this system, the shared environment is tractable: water can be sterilised, held in common between partners, and sampled directly. In addition, guppies are an established model in behavioural ecology, with readily quantifiable social behaviours^22,23^. Finally, fertilisation is internal, making the gonad an informative compartment alongside external surfaces and the intestine. Across three experiments, we paired a conventional male with a microbiome-perturbed female, providing a recipient community against which acquisition could be assessed. Partners either interacted freely (Contact), shared water across a mesh barrier designed to prevent physical contact while permitting waterborne microbial exchange (No Contact) or were housed in isolation (Fig. 1A). All tanks initially contained sterile water, limiting pre-existing microbial inputs while allowing fish to seed the shared medium. We progressively incorporated variation in host origin in the experiments: Lab, using laboratory-reared fish; Garden, using fish from a semi-natural Botanical Garden population; and Cross, combining the two origins in reciprocal pairings. We profiled the transcriptionally active microbial communities in external (skin and gill) and internal (gonad and intestine) compartments and the tank water, and quantified behaviour within Contact pairs. By comparing partners sharing the same water with and without physical contact, and quantifying their social interactions, we tested whether contact contributes to microbiome similarity, whether interaction patterns are associated with that similarity, and how these relationships vary with host origin and anatomy.

**Figure 1:**
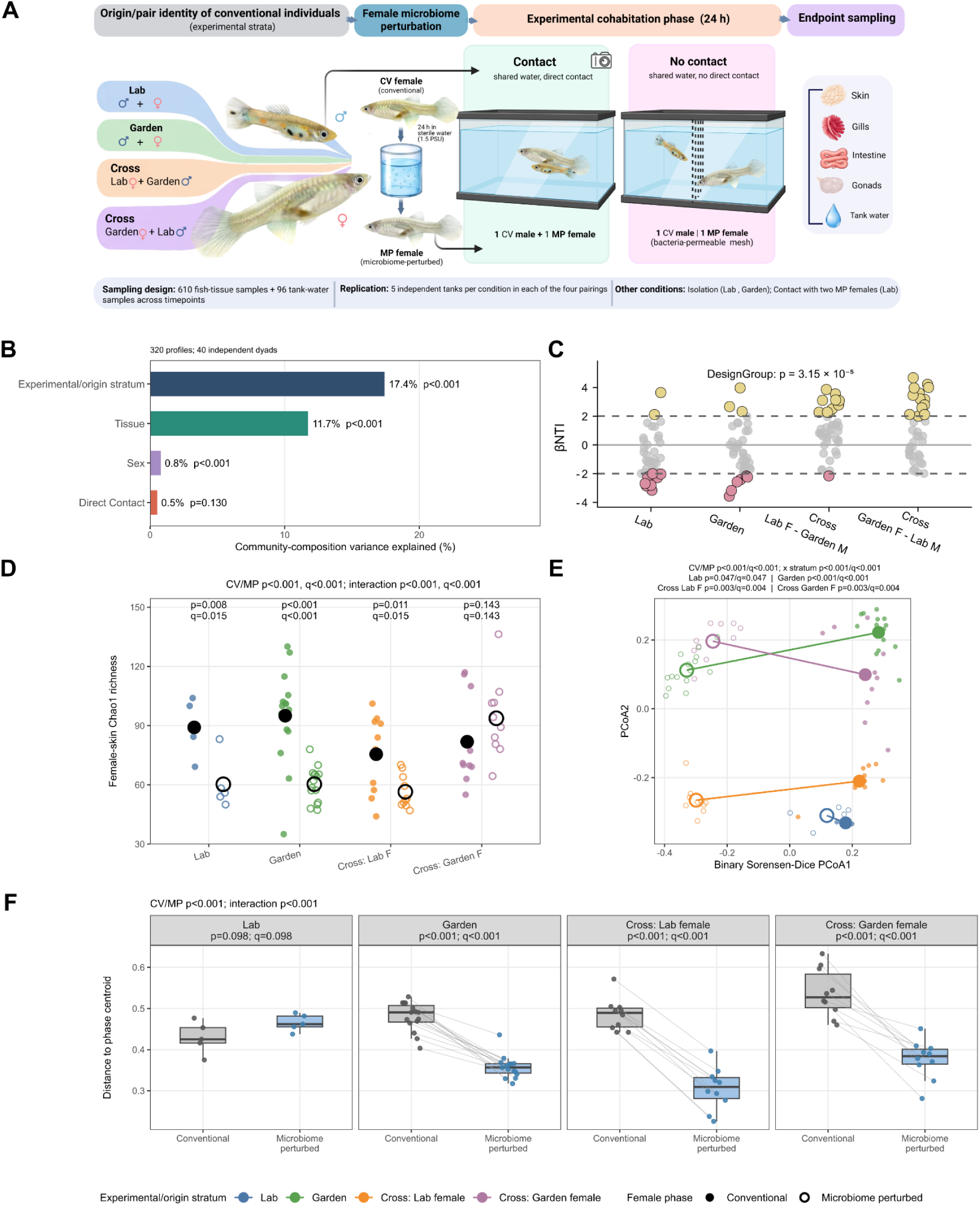
Host origin and microbiome perturbation establish distinct starting communities. **A**, Experimental design showing four origin/pairing strata, 24-h female perturbation and 24-h experimental social phase; Lab samples are independent, Garden and Cross skin samples are longitudinal. **B,** Sørensen–Dice PERMANOVA at the social endpoint (320 tissue profiles from 40 dyads). **C,** Partner-pair βNTI; dashed lines mark −2 and +2. **D,** female-skin Chao1 before and after perturbation (40 profiles per phase); black circles are means. **E,** Ordination of these 80 profiles; filled and open large circles are conventional and perturbed centroids, respectively. **F,** Distance to the phase centroid. Boxes show medians and interquartile ranges; whiskers extend to 1.5 times the interquartile range. Lines connect longitudinal Garden/Cross samples. Colours identify strata. Panels report raw p and Benjamini-Hochberg (BH) q values from PERMANOVA, richness models and dispersion tests. Full results are in Supplementary Fig. S1 and ESM S1.

## Results

### Host origin structures microbiome assembly

We first characterised the microbiota of conventional fish to establish which microbes were present before any manipulation. Across conventional fish from the Lab and Garden source populations, we profiled 110 tissue samples from 80 individuals (80 skin samples and 10 each from gill, gonad and intestine), which together contained 1,311 ASVs after contaminant and rare-feature filtering (sequencing depth in Methods). Dominant genera differed among tissues: skin was dominated by *Methyloparacoccus* and *Phytobacter*, whereas *Pseudomonas* and *Mycobacterium* dominated gill, gonad and intestine, together with *Enterobacter* in gonad and *Aeromonas* in intestine.

Across all cohoused fish, community composition was structured primarily by experimental origin (R² = 0.174; Fig. 1B). Phylogenetic null models^24^ also linked host origin to assembly patterns. Among comparisons classified as selection, partners from the same source population predominantly showed homogeneous selection (βNTI < −2; 14 of 19 comparisons), indicating that they were more phylogenetically similar than expected by chance, whereas heterogeneous selection predominated between partners from different populations (βNTI > +2; 24 of 25 comparisons), suggesting higher dissimilarity (Fig. 1C). Origin pairing was associated with the sign of βNTI (*p*<0.001), but not its magnitude (*p* = 0.709), consistent with more similar ecological filtering within origins and greater phylogenetic differentiation between origins.

Origin identity was similarly associated with substantial differences in baseline skin community composition across the four experimental-origin strata: among 80 conventional fish of both sexes (sex-adjusted Sørensen–Dice R² = 0.280, q = 0.0002; Supplementary Fig. S1A,B) and among the 40 conventional females entering the perturbation comparison (R² = 0.312, q = 0.0004; ESM S1 female-only baseline model). In the female CV–MP analysis, perturbation explained R² = 0.166 and varied among strata (interaction R² = 0.114; both q < 0.001; ESM S1 model hierarchy). We therefore retained origin in subsequent models. Perturbation altered skin richness (Chao1 q < 0.001) and composition (Sørensen–Dice R² = 0.165, q < 0.001; supported in each stratum, all q ≤ 0.047; Fig. 1D,E), with responses varying across tissues (Supplementary Fig. S1C–E). Perturbation also homogenised recipient communities in Garden and both Cross directions (all q < 0.001; Fig. 1F), establishing a perturbed baseline for assessing subsequent change.

### Contact effects are most evident in partners from different origins

Contact explained little microbiome compositional variation across experiments (R² = 0.005, p = 0.130; Fig. 1B) and did not significantly alter community composition within same-origin pairings relative to No Contact or isolation (Fig. 2A, Supplementary Fig. S2A). In Cross, however, contact explained 1.9% of variation (q = 0.021), without a supported contact-by-direction interaction (Fig. 2A,B, Supplementary Fig. S2B–D). Here, contact effects were detected at the external interfaces, explaining 6.1% of variation in gill (*R²* = 0.061, *q* = 0.031) and 5.7% in skin communities (*R²* = 0.057, q = 0.022; Supplementary Fig. S2B–D). Across the 40 independent female-skin endpoints, Contact was associated with lower Chao1 richness (*q* = 0.006) and Shannon diversity (*q* = 0.002), and a small compositional difference (*R*² = 0.031, *q* = 0.005; Fig. 2C,D; ESM female-skin models). A similar pattern was observed when both sexes were analysed (skin Shannon q = 0.041; Supplementary Fig. S2E). In the 30 longitudinally sampled Garden and Cross females, the richness difference persisted after adjustment for pre-contact values (−9.78 estimated ASVs, 95% CI −17.49 to −2.81; q = 0.020; Supplementary Results). Thus, contact altered community composition modestly, with effects most evident at external surfaces in partners from different source populations.

**Figure 2:**
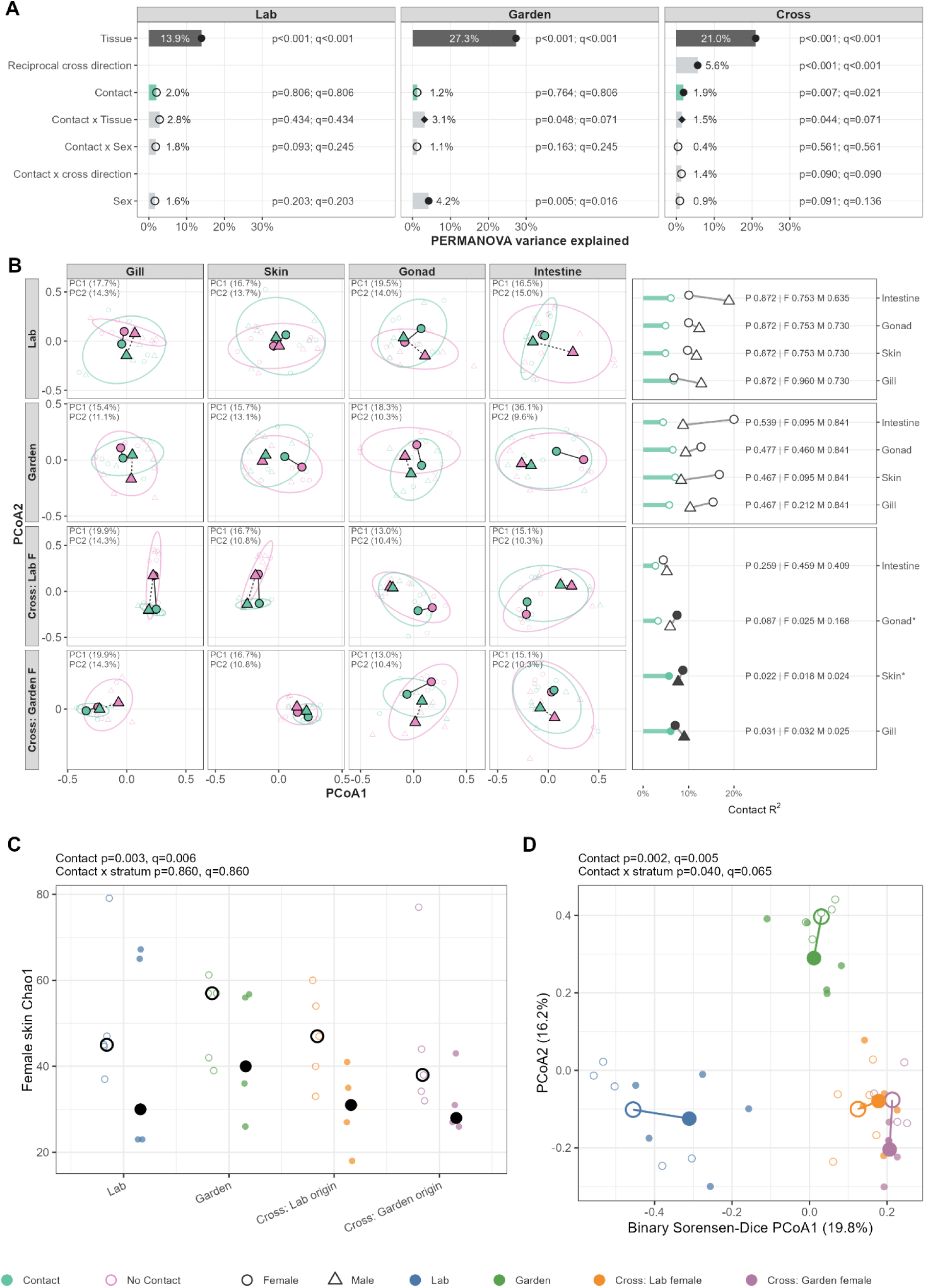
Contact effects on community composition depend on host origin and tissue. **A**, Binary Sørensen–Dice PERMANOVA effects in Lab, Garden and reciprocal Cross (10, 10, and 20 independent dyads, respectively; 80 fish and 320 tissue profiles). Bars show variance explained. **B,** Tissue ordinations with 68% normal ellipses and contact effects. Green bars show combined-sex effects; circles and triangles show female and male follow-ups. Filled symbols indicate BH q < 0.05; asterisks indicate supported Contact × sex interactions. **C,** Female-skin Chao1 (one sample per dyad; 20 Contact and 20 No Contact); large filled and open circles denote group means. **D,** Ordination of the same samples; large circles denote centroids. Colours identify origin strata. Panels report raw p and BH q values from restricted PERMANOVA and dyad-aware richness tests. Full results are in Supplementary Fig. S2 and ESM S2.

### Contact does not consistently increase partner similarity

To assess whether direct contact was associated with greater microbiome similarity between partners we distinguished absolute dissimilarity (Sørensen–Dice) from partner specificity, defined as the similarity of actual partners relative to design-matched random partners. Positive partner-specificity values indicate greater similarity between actual partners than between matched non-partners. Actual partners were more similar than random pairs in skin, gill and gonad under both treatments (Fig. 3A, Supplementary Fig. S3A). In the intestine, this comparison was supported under Contact (*q* = 0.013) but not No Contact (*q* = 0.479; Fig. 3A). Intestinal dissimilarity was also nominally lower under Contact than No Contact (difference = −0.081; p = 0.034, q = 0.138 across four tissues; Supplementary Fig. S3B). Moreover, a complementary null model likewise found lower Raup–Crick Bray–Curtis dissimilarity between actual partners than matched non-partners (difference = −0.254, permutation *p* = 0.0001). In this metric, partner specificity was stronger at external than internal sites (difference = −0.303, Holm-adjusted p = 0.038; Fig. 3B). The contact-associated change in absolute dissimilarity differed between internal and external compartments (interaction contrast = 0.107, 95% CI 0.043–0.169; *q* = 0.027; Fig. 3C,D). Contact was associated with greater similarity internally and lower similarity externally, although individual tissue contrasts did not survive multiple-testing correction (Fig. 3D, Supplementary Fig. S3B). The compartment difference was not statistically supported for partner-specific similarity (*p* = 0.089, q = 0.133; Fig. 3D).

**Figure 3:**
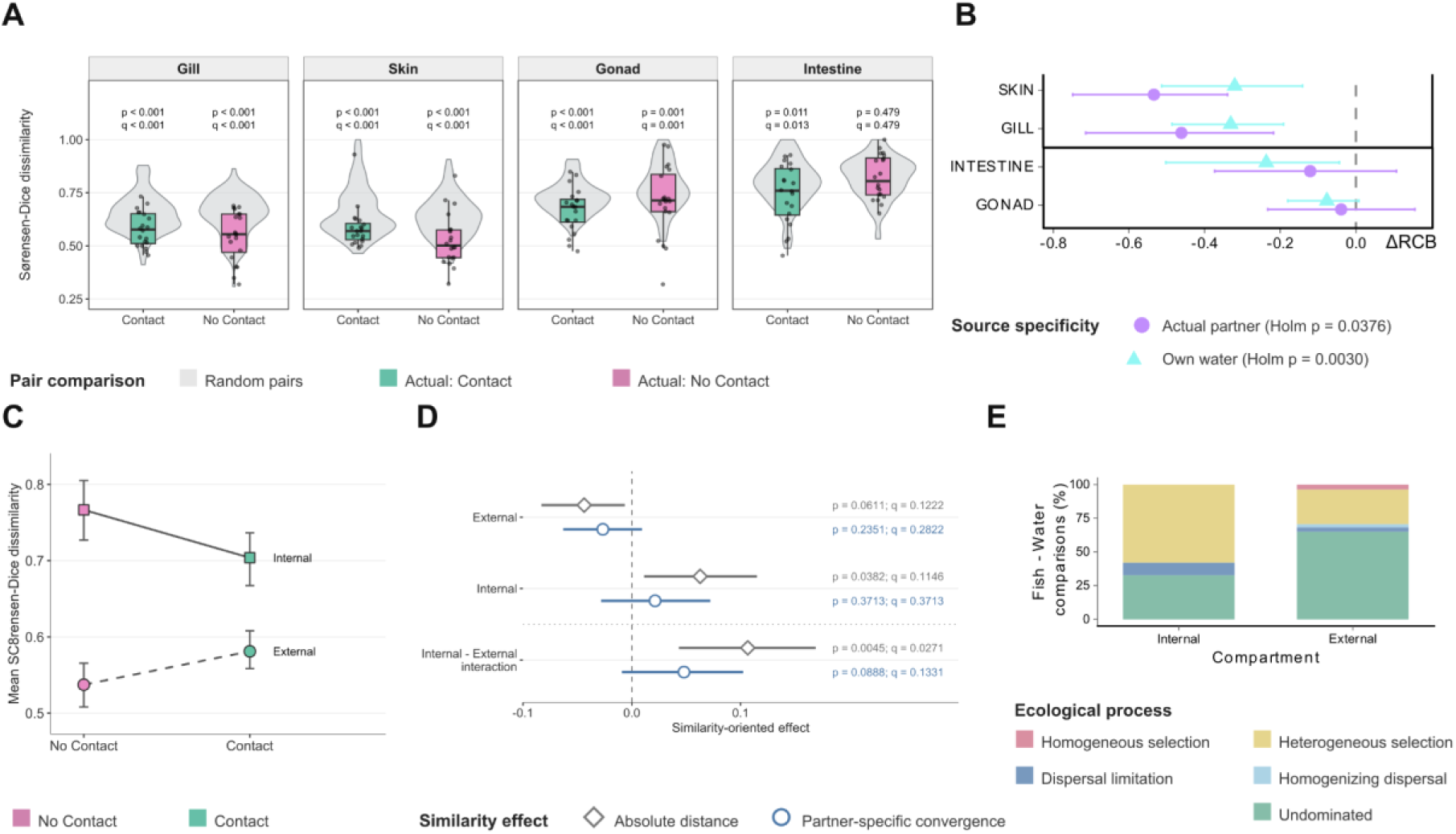
Partner similarity and environmental assembly vary across compartments. **A**, Binary Sørensen–Dice dissimilarity of actual female–male partners and design-matched random pairs (20 independent dyads per condition). Grey violins show random references; coloured boxes show actual-pair medians and interquartile ranges, with whiskers extending to 1.5 times the interquartile range. Lower values indicate greater similarity. Labels report one-sided matching p and BH q values. **B**, Specificity to the actual partner (purple) and own tank water (cyan) expressed as RCBray differences from matched controls (ΔRCB). Horizontal bars show uncertainty intervals; negative values indicate greater specificity, and legend values are Holm-adjusted p values. **C**, Mean partner dissimilarity by compartment and treatment, with 95% dyad-bootstrap intervals. **D,** Similarity-oriented contact effects on absolute distance (grey) and random-pair-adjusted convergence (blue), with 95% dyad-bootstrap intervals. **E,** Null-model process fractions in fish–water comparisons. Treatment tests use independent dyads or tanks. Full results are in Supplementary Fig. S3 and ESM S3.

To examine whether these anatomical patterns were accompanied by differences in environmental association, we compared each tissue with water from its own tank. Internal tissue–water comparisons predominantly indicated heterogeneous selection (93 of 160 comparisons, 58.1%), whereas selection occurred in only 29.4% of external comparisons, where undominated processes prevailed (Fig. 3E). Own-water specificity was also stronger externally (difference = −0.250, Holm-adjusted *p* = 0.003; Fig. 3B) and did not differ detectably with contact (permutation *p* = 0.559; Supplementary Table S3).

Finally, by housing two females with one male, we tested whether increasing host density, and thus presumably opportunities for direct contact, increased partner-specific similarity. Despite numerically longer focal body contact (19.60 versus 13.18 s per session), neither the overall treatment effect (*p* = 0.858) nor the contrast with single-female Contact tanks (*q* = 0.929) indicated greater similarity. The two females were also no more similar to each other than to the male (Supplementary Fig. S3C–F).

### Environmental association is stronger at external surfaces

We used FEAST^25^ to estimate contributions to recipient communities from the partner, matched tank water, the recipient’s pre-contact community and unknown sources. In the balanced Lab subset, source mixtures differed among tissues (R² = 0.506, p = 0.0017). The estimated water fraction was about 70% lower internally than externally (difference = −0.172, 95% CI −0.215 to −0.123, q = 0.0043; Fig. 4A,B), whereas the partner fraction tended to be higher internally (q = 0.0513; Fig. 4A,B, Supplementary Fig. S4A). Mean water and partner-prior fractions were 24.4% and 18.6% externally, versus 7.2% and 29.0% internally. Descriptive water-to-partner ratios were therefore 1.32 and 0.25, a 5.3-fold difference between compartments. Recipient-baseline and unknown source fractions did not differ significantly among tissues.

**Figure 4:**
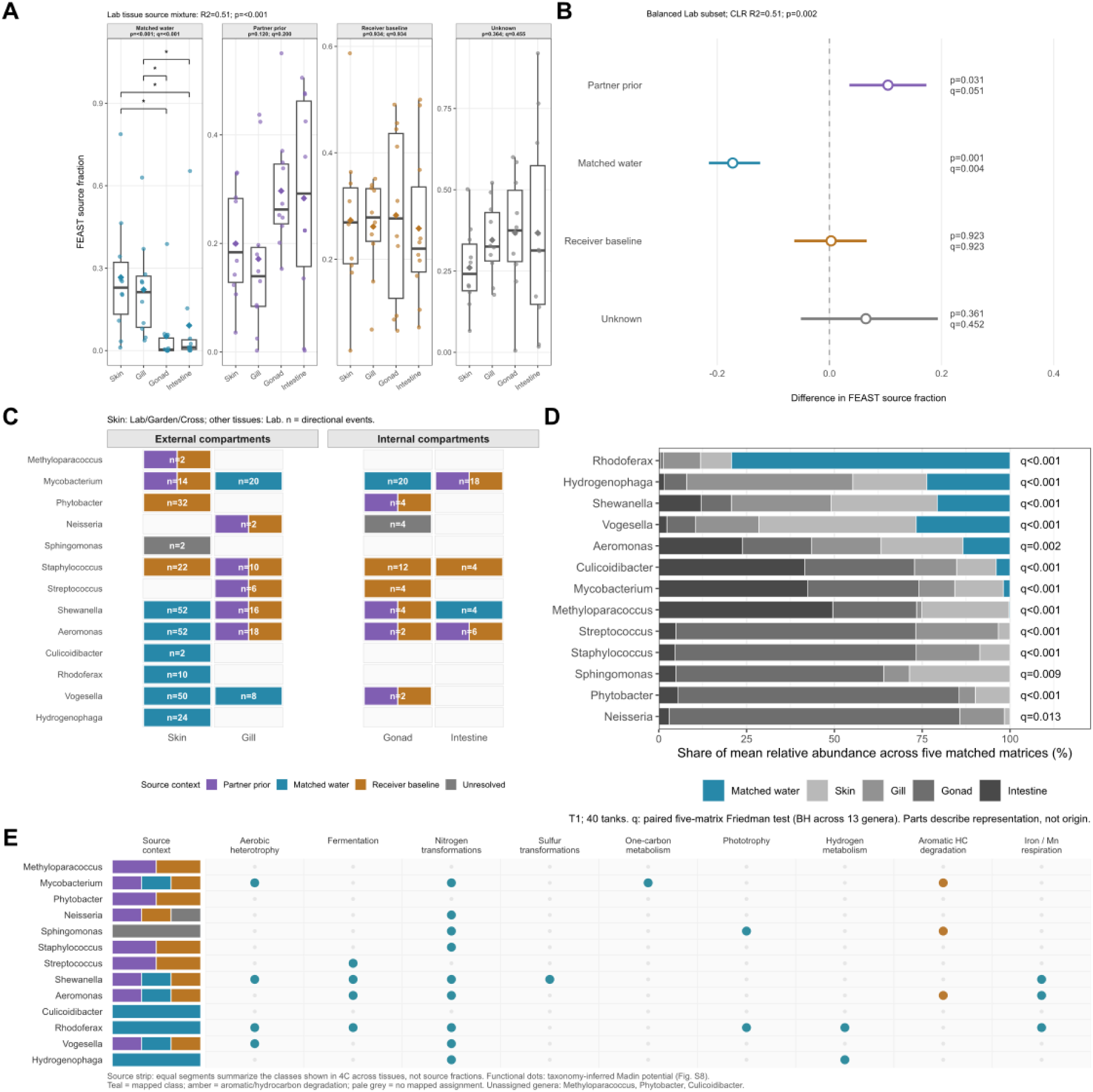
Source attribution and taxon associations vary across anatomical sites. **A**, Whole-community FEAST source fractions. Plots compare tissues in the balanced Lab design; brackets indicate paired contrasts (*BH q<0.05, **q<0.01). **B**, Paired internal-minus-external source-fraction differences; points show means and bars are 95% dyad-bootstrap intervals. **C**, Source-informed evidence classes for taxon–tissue combinations with an eligible primary FEAST context. Purple, blue and amber segments indicate detection in the partner before contact, matched water and recipient baseline; grey indicates unresolved context. Segment widths represent overlapping evidence classes, not source contributions; n denotes evaluable directional events. Garden/Cross contribute skin data only. **D**, Each genus distribution of mean relative abundance across water and four endpoint tissues (40 tanks, five matched matrices per tank); each bar totals 100%. Labels report BH q values from paired Friedman tests. **E**, Taxonomy-inferred functional assignments; dots indicate annotations, not measured activity. Full results are in Supplementary Fig. S4 and ESM S4.

We next examined 30 taxon–tissue combinations with eligible pre-contact source sets. Their genera were nominated from Contact–No Contact abundance, partner-sharing or convergence (Fig. 4C; ESM candidate-lineage tables). Taxon-level evidence showed a similar anatomical pattern. Among the evaluable taxon–tissue combinations (18 external and 12 internal), water-associated classes were more frequent externally (44% versus 17%), whereas host-associated classes (partner or recipient baseline) were more frequent internally (75% versus 50%; Fig. 4C). Recurring source attribution identified three candidate groups. *Phytobacter*, *Staphylococcus*, *Streptococcus* and *Methyloparacoccus* were primarily host-associated; *Culicoidibacter*, *Rhodoferax* and *Hydrogenophaga* were environment-associated. *Mycobacterium*, *Shewanella*, *Aeromonas* and *Vogesella* shifted attribution among tissues, consistent with dispersal generalism (Fig. 4C). Relative-abundance distributions were broadly concordant with these assignments: host-associated candidates were more strongly represented in tissues, whereas water-associated genera were represented across sample types (Fig. 4D). Source attribution thus indicates association with a potential source, rather than exclusive occurrence in that source or a demonstrated transfer route.

Taxonomy-inferred functions also differed between water and host communities: seven of ten groups were enriched in water and one-carbon metabolism was enriched in host tissues (Supplementary Fig. S4C). Dispersal generalists had the broadest annotated repertoire (mean of 3.8 functions per genus, versus 2.7 for environment-associated and 0.5 for host-associated taxa) and uniquely included aromatic-compound and hydrocarbon degradation annotations (Fig. 4E). Traits associated with alternative electron acceptors or inorganic energy sources occurred in six of seven non-host-associated genera but no host-associated genera (p = 0.015, Fisher’s exact test). Direct contact, in contrast, was not associated with changes in any functional group after multiple-testing correction (Supplementary Fig. S4D,E). The only nominal exception was aromatic compound and hydrocarbon degradation, which declined under Contact in skin and intestine (Supplementary Fig. S4F). This pattern coincided with declines in *Acinetobacter* and *Mycobacterium* and an increase in *Aeromonas*, which was attributed to water at these sites (Supplementary Fig. S4H).

### Social interaction intensity tracks intestinal microbiome composition

Within Contact dyads, correlated behavioural measures were combined into standardised interaction-frequency and interaction-duration indices (Supplementary Fig. S5A). Both varied among experimental settings (frequency q = 0.009; duration q = 0.018), with Garden fish interacting least (Fig. 5A).

**Figure 5:**
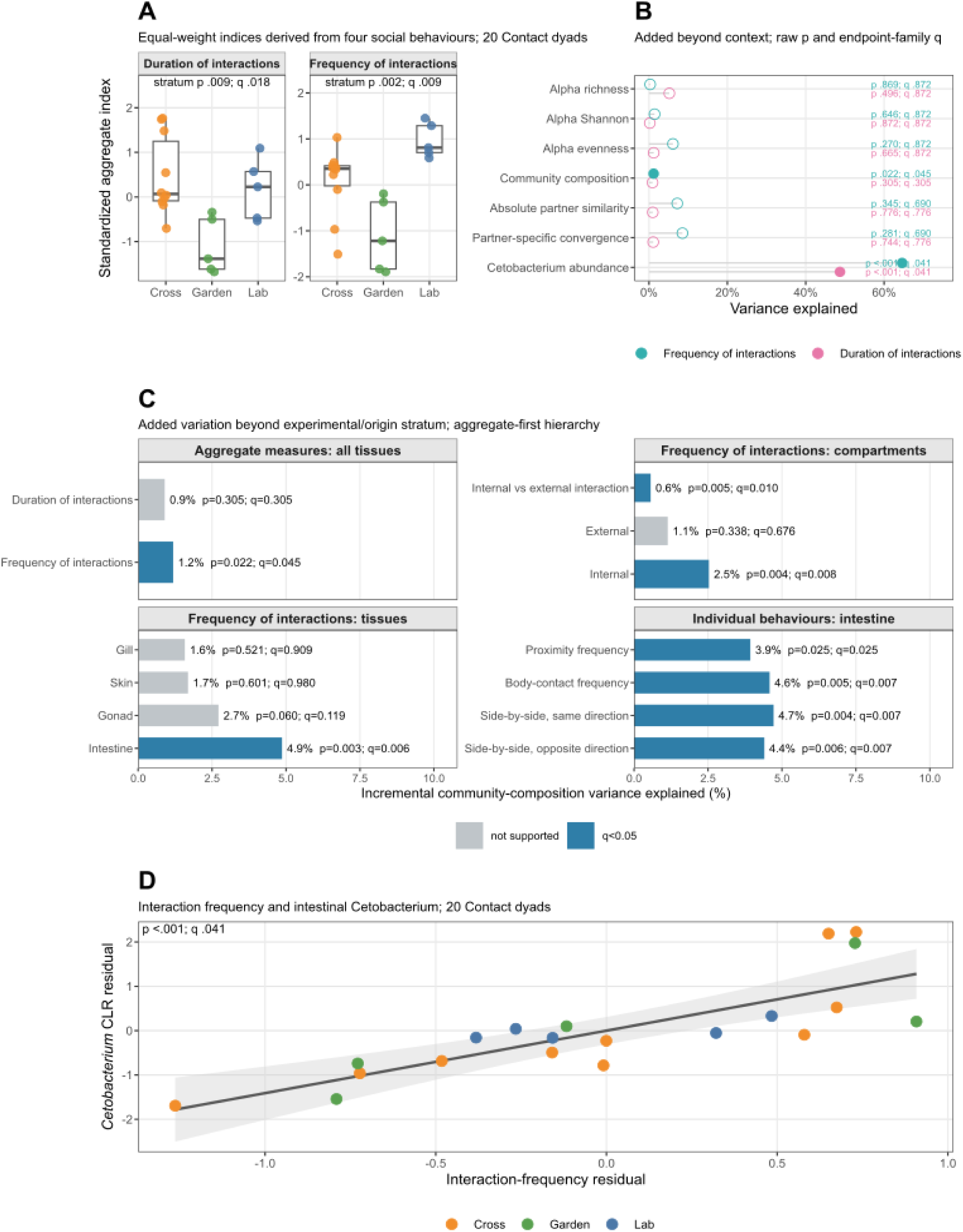
Social interaction frequency is associated with intestinal microbiome composition and *Cetobacterium* abundance. **A**, Equal-weight duration and frequency indices across experimental settings (20 independent Contact dyads), each combining four standardised behaviours. Boxes show medians and interquartile ranges, whiskers extend to 1.5 times the interquartile range; points represent dyads. **B,** Incremental variance explained by each index beyond stratum in diversity, composition, partner similarity, convergence and intestinal *Cetobacterium*. **C,** Composition effects by compartment and tissue, followed by prespecified intestinal behavioural component tests. Points in B and bars in C show incremental explained variance; labels report raw p and BH q values. **D,** Stratum-adjusted intestinal *Cetobacterium* centred log-ratio abundance versus interaction frequency in the same dyads. The descriptive line has a 95% model confidence band; p < 0.001 and q = 0.041 derive from dyad-level permutation tests. Full results are in Supplementary Fig. S5 and ESM S5.

Neither index showed a supported association with alpha diversity, absolute partner similarity or partner-specific convergence (Fig. 5B). However, interaction frequency explained 1.2% of compositional variation beyond experimental context (q = 0.045), with stronger associations internally (2.5%, q = 0.008), particularly in the intestine (4.9%, q = 0.006). All four behavioural components (proximity, body contact and side-by-side swimming in either direction) were associated with the intestinal composition (Fig. 5C), and the association was also supported using Bray–Curtis dissimilarity (R² = 0.050, q = 0.013; Supplementary Fig. S6D).

Interaction frequency and cumulative interaction duration were positively associated with intestinal *Cetobacterium* abundance (q = 0.041), explaining 63% and 50% of variation, respectively (Fig. 5B,D). BLASTn analysis identified the corresponding amplicon sequence variants as *Cetobacterium somerae* (99.8% identity). Each behavioural component showed a similar positive association (Supplementary Fig. S5E). However, *Cetobacterium* occurred under both treatments and was not significantly enriched under Contact. Its abundance thus tracked interaction intensity within Contact dyads rather than the presence of physical contact alone.

## Discussion

Social interactions are important drivers of host–microbiome assembly across a variety of animal models, including humans^7–9^. Sociality is not confined to physical interactions: animals also inhabit and continually modify the environments through which microbes disperse. This makes the shared environment a key component of the ecological relationship between hosts, although its contribution has been difficult to distinguish from that of direct contact. Here, we experimentally restricted physical contact while retaining shared water, and examined community composition, partner similarity and source associations across four body compartments.

Our results identify the shared environment as the predominant contributor to microbial similarity across tissues. Cohabiting partners were generally more similar than matched non-partners even without physical contact, whereas contact did not consistently increase partner-specific similarity. Increasing animal density and the opportunity for interaction likewise provided no evidence of greater microbial similarity. Microbiome resemblance between social partners can therefore arise without direct contact. This held even for gonads: whereas blocking insemination made mates’ cloacal communities diverge in kittiwakes^26^, guppy partners’ gonadal communities resembled each other more than random pairs even when mating was impossible, suggesting that the reproductive microbiome of aquatic hosts is also open to the shared medium^27^.

The effect of direct contact on microbiome assembly was modest and differed across compartments, tending to increase microbiome similarity in internal compartments while reducing it in external ones. Only in the gut, contact was associated with greater microbiome similarity between partners, although this contrast was only nominally significant; its robustness and reproducibility require further investigation. These results thus reveal a counterintuitive pattern. Although direct contact is most frequent and most visible at external surfaces, these surfaces appear to be governed largely by the shared medium, whereas any partner-specific signature of contact may be more detectable internally.

Like the effects of contact, the environmental contribution depended strongly on anatomy. Community assembly theory distinguishes dispersal, which supplies potential colonists, from selection, which influences their establishment^4^. In zebrafish, dispersal between hosts can outweigh host genotype, and immigration from the environment is a primary determinant of gut association^28,29^. External communities showed greater attribution and specificity to tank water, whereas internal communities more frequently exhibited heterogeneous selection relative to water. Source attribution revealed the same anatomical gradient: in the balanced Lab subset, water attribution was about 70% lower internally than externally, and the water-to-partner ratio fell from 1.32 to 0.25. This gradient is consistent with continual environmental reseeding of skin and gills and stronger ecological filtering internally, potentially favouring host-associated lineages distinct from those in the surrounding water. This pattern also mirrors comparative surveys showing that fish skin communities track bacterioplankton composition and habitat, whereas gut communities track host species^30,31^. Microbes have been proposed to differ in whether they experience hosts as discrete islands or as part of a continuous landscape^15^. Our results suggest that the same host can represent both, with external surfaces embedded in the surrounding environment and internal compartments functioning more like islands. Microbial insularity may therefore be a property of the receiving tissue as much as of the microbial lineage itself. If so, lineages confined to internal compartments may evolve greater host specificity, consistent with patterns observed in dispersal-limited gut bacteria across mammals^32^. Source attribution, however, has limitations: a partner-associated taxon may reach another fish through water seeded by that partner, so attribution to a host source does not necessarily establish direct physical transfer.

Community composition and assembly patterns depended strongly on host origin. Homogeneous selection predominated between same-origin partners and heterogeneous selection predominated between partners of different origins, consistent with divergent filtering, as reported for cohoused mice, pufferfish and guppy ecotypes^33–35^. In addition, contact effects became clearer between partners from different sources and at external surfaces, yet did not translate into greater partner similarity. Two explanations are compatible with this. Greater initial divergence may provide more scope for detectable change, while newly encountered microbes may be filtered differently by hosts with different community histories, altering composition without making communities more alike. The lower skin richness of females under contact also suggests that exposure can be associated with community reorganisation rather than simply adding taxa. Physical interaction may also alter the skin directly: male harassment is costly to female guppies^36^ and stress alters fish skin communities^37^.

Microbial traits may help explain which taxa can negotiate the different environments. In wild mice, social associations predominantly tracked anaerobic bacteria, whereas shared space was more strongly associated with aerotolerant, spore-forming taxa^15^. Environmental survival may therefore help determine which microbes remain available for acquisition between encounters. Source associations and occurrence patterns distinguished predominantly host-associated candidates (*Phytobacter*, *Staphylococcus*, *Streptococcus* and *Methyloparacoccus*) from water-associated candidates (*Culicoidibacter*, *Rhodoferax* and *Hydrogenophaga*) within this experiment. These assignments partly align with published ecology, including the occurrence of Staphylococcus in healthy fish skin^38^ and the occurrence of *Rhodoferax* and *Hydrogenophaga* in wastewater systems^39,40^. However, *Methyloparacoccus* has been isolated from pond water^41^ and *Culicoidibacter* from the gut of biting-midge larvae^42^, illustrating why source attribution in this experiment should not be equated with genus-wide habitat specialisation. Other genera, including *Mycobacterium*, *Shewanella*, *Aeromonas* and *Vogesella* were dispersal-associated, shifting source attribution across anatomical sites and had broader predicted functional repertoires. Such flexibility is consistent with the capacity of some opportunistic pathogens to persist outside hosts and colonise them when conditions permit^43^. Fish-associated *Mycobacterium*, for example, can persist in tank biofilms and spread through ingestion of infected tissue^44^. In laboratory mice, taxa exchanged horizontally between separately housed lines were likewise enriched for genera with pathogenic representatives^45^. These patterns extend observations in natural and captive populations where social and environmental contributions were inferred from spatial overlap, social networks and co-housing designs^7,15,16,20,46,47^. Our results show that source association also varies with the receiving tissue, thereby further suggesting a role for host filtering in microbiome sharing and assembly.

Social behaviour adds another dimension to microbiome assembly because it may alter conditions for microbes already within a host, as well as opportunities for exposure. Studies in baboons and chimpanzees link social interactions to gut community composition and diversity^7,8^; more recently, grooming-network centrality and dominance rank predicted bacterial abundances in wild macaques^47^, while territorial intrusions were associated with gut diversity and pairwise microbiome similarity in red squirrels^46^. Here, we examined how variation in social behaviour was associated with microbiome composition and similarity between partners. Neither interaction frequency nor duration showed a supported association with partner similarity or partner-specific convergence in any compartment. Interaction frequency was, however, associated with intestinal community composition, and both frequency and duration of social interactions tracked the abundance of the intestinal symbiont, *Cetobacterium somerae,* an anaerobic gut bacterium with reported nutritional and protective effects^48–51^. At the same time, *Cetobacterium* was not significantly enriched under Contact, nor attributed to the partner. This may be attributable to the predominance of the taxon in Garden and Cross fish, which could provide a rationale for the absence of a contact effect in the pooled dataset. Social behaviour might favour resident gut bacteria, alter exposure to waterborne microorganisms, or itself respond to microbiome state^3^. These associations therefore identify a candidate link between sociality and gut ecology, although they do not represent evidence of direct transfer or causation. They suggest that behavioural and environmental effects do not necessarily act independently: rather, they may be interdependent, a possibility that requires experimental manipulation of both components.

Some limitations define the scope of our conclusions. First, our 24-h experiment captures acute community responses rather than durable colonisation. Extending the duration of cohabitation and incorporating longitudinal sampling of the same individuals would help distinguish persistent colonisation from transient microbial detection. Second, source attribution cannot reliably discriminate between shared strains and closely related taxa acquired independently, nor can it resolve the direction of microbial transfer when hosts themselves seed the environment. Strain-resolved longitudinal sampling of hosts and their environment, combined with experiments using defined microbial communities (e.g. testing taxon-specific mechanisms in germ-free recipients), would provide a critical next step towards establishing causality, assessing the capacity of individual strains to colonise new hosts, and disentangling microbial dispersal from host-mediated ecological filtering. For these reasons, we refer to microbial sharing rather than demonstrated transmission. A further question is whether a richer natural environmental microbial reservoir would reinforce or compete with the microbial pool seeded by the fish. By starting with sterile water, our experimental design provides a tractable system for investigating shared environmental exposure but cannot establish how these processes operate in the presence of an established environmental microbial community. Finally, we used water as the shared environment because it can be directly accessed and sampled. Air also disperses bacteria, but desiccation may impair the survival of some taxa, whereas water provides a continuous transport medium over short and long distances. Whether terrestrial environments produce different balances between contact and environmental exposure therefore remains an open, testable question.

Our findings show that the shared environment, physical contact and social behaviour leave distinct signatures on the assembly of host-associated microbiomes. The shared environment is a major contributor to microbial similarity across body sites: partners came to harbour similar communities in external and internal compartments without ever touching. Direct contact had more limited and compartment-dependent effects, tending to promote microbiome similarity internally but not externally. By contrast, the intensity of social interactions was associated with intestinal community composition and the abundance of a gut symbiont, without increasing microbiome convergence between partners. Social associations therefore cannot be interpreted simply as evidence of direct microbial transfer. Instead, our results support a metacommunity perspective on social microbiome assembly^52–55^, in which the shared medium continuously connects hosts through microbial dispersal, tissue-specific filtering determines which lineages establish, and behaviour modulates both exposure and persistence. Testing this framework will require tracking microbial strains across hosts and their shared environments, determining their capacity to colonise different tissues, and identifying the genetic basis of their ecological strategies. Which traits enable microbes to specialise within hosts, persist outside them or disperse successfully between these habitats—and what trade-offs exist among these capacities—remain fundamental open questions.

## Materials and Methods

### Fish origin and husbandry

We used two captive stocks of guppies (*Poecilia reticulata*) derived from the same wild population (wild-caught in 2002 from the Lower Tacarigua River, Trinidad)^56^. The laboratory stock (Lab) was maintained under standardised conditions. The Botanical Garden stock (Garden) was established from the laboratory stock in 2013 and subsequently maintained under semi-natural conditions in an outdoor/indoor pond at the University of Padua. Although they share a common ancestry, we refer to these stocks as distinct source populations because they have experienced different rearing histories and environments for approximately 35–40 generations. Fish were housed in 60-L tanks containing 50 individuals each, with an approximately 1:1 sex ratio. Tanks were maintained at 26 ± 1 °C under a 12 h:12 h light photoperiod. Fish were fed a mixed diet of shrimp nauplii (*Artemia salina*) and commercial dry food (AquaYama®), supplemented weekly with frozen chironomid larvae.

### Experimental design and treatments

Three experiments to investigate microbiome sharing under different biological contexts followed the same sequence of female microbiome perturbation and social exposure, but differed in fish origin and pairing design (Fig. 1A). The Lab and Garden experiments paired fish from the same source population to assess microbial sharing within each of two rearing environments. The Cross experiment assessed sharing between source populations using reciprocal pairings: Lab males with Garden females and Garden males with Lab females. To track microbial sharing among individuals, we generated fish with two distinct microbial backgrounds. Conventional fish (hereafter CV) retained the naturally variable microbiota of their source population, whereas microbiome-perturbed females (hereafter MP) provided a deliberately altered and more homogeneous recipient state. Combined with the characteristic mating behaviour of guppies and their frequent, quantifiable male–female interactions, this contrast established a donor–recipient framework for tracking microbiome dynamics and microbial sharing.

To generate the microbiome-perturbed (MP) group, CV females were transferred to sealed, sterile glass tanks at a maximum density of seven fish per tank. Each tank contained 1 L of water at a salinity of 1.5 PSU, autoclaved at 121 °C for 15 min before use.

Females remained in this water for 24 h, while conventional (CV) fish were maintained under conventional conditions. CV males and MP females then entered a further 24-h social-exposure phase (described below).

The primary comparison was between the **Contact** and **No Contact** treatments. Contact tanks housed one CV male and one MP female that could interact physically. No Contact tanks housed one CV male and one MP female separated by a mesh barrier with 2.5-mm openings, designed to prevent physical contact while allowing waterborne microbial exchange. The Lab and Garden experiments also included an **Isolation** treatment, with one MP female per tank. Lab additionally included a separate **two-female Contact** treatment, with one CV male and two MP females per tank.

For pooled analyses, we defined a four-level **experimental/origin stratum**: Lab, Garden, Cross Lab-female × Garden-male, and Cross Garden-female × Lab-male. This factor captures the linked structure of experiment, rearing environment and pair origin: same-origin Lab and Garden pairs were studied in their respective experiments, whereas reciprocal mixed-origin pairs were studied in Cross. We therefore included stratum as a blocking and adjustment factor in pooled analyses. The effect of reciprocal pairing direction was assessed separately within Cross.

Cohabitation treatments were conducted in 3.5 L sterile polycarbonate tanks (Tecniplast S.p.A., Italy) filled with 1 L sterile freshwater (1.5 PSU). In the Cross experiment, inter-population pairings were tested using the two reciprocal crosses (Garden male × Lab female and Lab male × Garden female) under each of the Contact and No Contact conditions; results are reported by cross direction. Pairing strategies differed among experiments. In the Lab experiment, males and females were always paired from different stock tanks to minimize previous familiarity between individuals and maximize the chance of interactions. In the Garden experiment, no pairing criteria were applied because all fish originated from the same semi-natural population. In the Cross experiment, all pairs consisted of individuals originating from different source populations; therefore, no additional pairing criteria were required. At the end of each 24-h co-housing treatment, all fish were euthanized and immediately transferred to sterile 1.5-mL microcentrifuge tubes kept on ice and processed for dissection.

For pooled analyses, Lab, Garden and the two reciprocal Cross directions formed a four-level experimental/origin stratum. This factor adjusted for the linked experiment, rearing environment and origin pairing; the two directions were also compared within Cross.

#### Lab experiment

Fish were randomly selected from the laboratory stock and transferred to five 8-L polycarbonate tanks (Tecniplast, Italy). These tanks were connected to a semi-open recirculating system in which shared water passed through mechanical and activated-carbon filters followed by UV treatment.

Fish were maintained for at least two months at a 1:1 sex ratio (9 females and 9 males per tank), establishing five conventional (CV) stock groups with a known housing history.

A total of 55 CV individuals (35 females and 20 males) was used. For baseline CV sampling, one female and one male from each stock tank were euthanised and immediately transferred to sterile 1.5-mL microcentrifuge tubes pending dissection. After the MP treatment, five females were sampled as the MP group, euthanised and stored for subsequent dissection. The remaining 25 females entered the 24-h co-housing phase. In this experiment, separate fish were sampled at the CV, MP and social-exposure endpoints because internal tissue collection required euthanasia.

#### Garden experiment

Thirty CV fish (15 females and 15 males) were collected from the Botanical Garden pond and transported to the laboratory in pond water. Before perturbation, skin mucus was sampled from each fish using a sterile swab, with 10 strokes from the operculum to the caudal peduncle (Graziano et al., 2026, submitted). Swabs were placed in sterile 2-mL tubes containing 200 µL DNA/RNA Shield (Zymo Research) and stored at −80 °C. After the 24-h perturbation, MP females were swabbed again using the same procedure. CV males and MP females then entered the social-exposure treatments.

#### Cross experiment

Forty CV fish were used: 10 females and 10 males from each source population. Baseline skin samples were collected and processed as described for Garden. CV males remained in water from their source population before social exposure. After perturbation, MP females were swabbed again. Fish were then assigned to reciprocal pairings—Lab females with Garden males and Garden females with Lab males—under Contact and No Contact conditions.

### Behavioural analyses

Behaviour was assessed in 20 Contact dyads: five in Lab, five in Garden and five in each reciprocal Cross direction. Five additional Lab tanks containing one CV male and two MP females were analysed separately. Tank and sterile-water conditions were the same as those used for the microbiome experiment. Opaque tank walls prevented visual interactions between adjacent tanks.

Behaviour was recorded with four Panasonic HC-V180 HD cameras positioned 50 cm above the tanks. Recordings lasted 20 min and were collected at 0, 9 and 24 h of cohabitation. After camera setup, the experimenter left the room and fish were left undisturbed. The first minute of each recording was excluded to reduce the influence of disturbance associated with setup.

Videos were analysed using EthoVision XT (Noldus Information Technology, Wageningen, the Netherlands). Extracted variables included body contact, proximity, side-by-side swimming in the same and opposite directions, and swimming velocity (Supplementary Methods). Microbiome analyses used two dyad-level indices: interaction frequency and interaction duration. Each index was the equal-weight mean of four standardised log(1 + value) components: proximity, body contact, same-direction swimming and opposite-direction swimming. The frequency index used event counts; the duration index used cumulative times. Both composite indices were subsequently standardised across the 20 Contact dyads. Component correlations and movement variables excluded from these indices are reported in Supplementary Fig. S5A and ESM S5.

These indices were related to microbiome diversity, composition, partner similarity and taxon abundance using the dyad-level analyses described below.

### Tissue and water sampling

Fish were euthanised using tricaine methanesulfonate (MS-222; 400 mg L−1) in sterile water. Skin, gill, intestinal and gonadal samples were collected using sterile instruments to minimise cross-contamination.

In Lab, all four sample types were collected from the CV, MP, Contact, two-female Contact, No Contact and Isolation groups.

In Garden and Cross, skin mucus was sampled longitudinally, whereas gill, intestinal and gonadal samples were collected at the end of social exposure.

Dissections were performed in a Class II biological safety cabinet. Fish were placed on a soft sponge covered with aluminium foil that had been autoclaved at 121 °C for 15 min; the foil was replaced between fish. Sterile pins were used to secure each fish. Pins were decontaminated between fish using sequential applications of ethanol, bleach and RNaseZap. Forceps were similarly treated between tissues, heated in a dry-bead steriliser and cooled in sterile water before reuse. Single-use scalpel blades and sterile swabs were used. Before skin sampling, excess water was wicked away at the snout with sterile absorbent paper to reduce waterborne microbial carry-over. Skin mucus was collected with 10 gentle swab strokes from the operculum to the caudal peduncle, after which the other tissues were dissected.

Each sample was placed in a sterile 2-mL tube containing 200 µL DNA/RNA Shield (Zymo Research) and stored at −80 °C until extraction.

At each experimental stage, 1 L of water was collected and vacuum-filtered through a sterile 0.22-µm membrane. Filters were transferred to sterile 15-mL tubes and stored at −20 °C. DNA was extracted using the DNeasy PowerWater Kit (Qiagen) according to the manufacturer’s instructions.

### RNA extractions, reverse transcription and sequencing

Nucleic-acid extraction, reverse transcription and preparation of samples for sequencing were performed in a Class II biological safety cabinet to minimise contamination.

Total RNA was extracted from tissue samples using the Quick-DNA/RNA Microprep Plus Kit (Zymo Research) according to the manufacturer’s instructions, with tissue-specific modifications described by Graziano et al. (*in press*).

RNA was reverse-transcribed using SuperScript IV Reverse Transcriptase (Thermo Fisher Scientific) according to the manufacturer’s instructions. The resulting cDNA was used as the template for bacterial 16S rRNA amplicon sequencing.

The V3–V4 region was amplified with primers 341F (5′-CCTACGGGNGGCWGCAG-3′) and 806R (5′-GGACTACHVGGGTWTCTAAT-3′)^57,58^. Library preparation and sequencing were performed by BMKGENE (Germany) using an Illumina NovaSeq platform with 250-bp paired-end reads.

### Sequence processing and taxonomic assignment

The ASV count table, taxonomic assignments and sample metadata were combined in a phyloseq object in R (version 4.5.1).

Paired-end amplicon reads were processed using DADA2^59^ in R (version 4.5.1) within a containerised environment. Forward and reverse files were matched by sample identifier and checked for correspondence. Read quality was inspected with plotQualityProfile for 10 samples in each read direction.

Reads were filtered with fastqPairedFilter using trimLeft = 10, truncLen = c(250, 250), maxN = 0, maxEE = 2 and truncQ = 2. Thus, 10 nucleotides were removed from the start of each read, truncation was specified at position 250, reads containing ambiguous bases or exceeding the expected-error threshold were discarded, and reads were truncated at the first base with a quality score ≤2.

Filtered reads were dereplicated with derepFastq. Forward and reverse error models were estimated separately with learnErrors, and ASVs were inferred with dada. Denoised read pairs were merged with mergePairs and combined into a count table with makeSequenceTable. Chimeras were removed de novo with removeBimeraDenovo.

Sample identifiers in the non-chimeric count table were matched to the sample map and checked before downstream analysis. ASVs were classified from kingdom to genus using assignTaxonomy and the SILVA non-redundant 99% training set, release 138.2^60^.

Sample metadata were linked to the sample map using unique sample identifiers. The resulting metadata table was indexed according to sample identifiers and integrated with the non-chimeric ASV abundance table and taxonomic classification using the phyloseq package^61^. The resulting phyloseq object contained the ASV abundance matrix, taxonomic assignments, and associated sample metadata for subsequent analyses.

Extraction blanks for tissue and water processing were sequenced alongside biological samples and used to identify potential contaminants.

### Analysis inputs and metadata matching

Before endpoint-specific filtering, the count and taxonomy object contained 710 samples and 12,479 ASVs. Metadata were matched to samples by unique identifier rather than by row order.

### Taxonomic and contamination filtering

Non-bacterial features and features assigned to mitochondria or chloroplasts were removed before diversity analysis. Contaminant screening was performed separately for tissue and water because the extraction matrices differed. Under the primary Blank10 rule, an ASV was flagged within a matrix if it occurred in both extraction blanks, was more prevalent in blanks than in biological samples, and had a mean relative abundance at least 10 times greater in blanks. Blank5 sensitivity analyses used the same prevalence criteria and a fivefold abundance threshold. Counts for flagged ASVs were set to zero only in the corresponding matrix. Blank10 flagged five tissue ASVs and three water ASVs; Blank5 flagged ten tissue ASVs and six water ASVs.

Filtering depended on the endpoint. Alpha diversity was calculated after taxonomic cleaning and Blank10 screening, without the additional rare-feature filter, to retain the singleton and doubleton counts used by Chao1. Binary Sørensen–Dice distances, PCoA, PERMANOVA and convergence analyses used Blank10 followed by minTotal10/minPrev2 filtering, retaining 1,899 ASVs in 641 eligible samples. Differential-abundance models used counts or compositional transformations with their specified prevalence filters. FEAST used matrix-screened source and recipient count tables without rarefaction.

No single stochastic rarefaction was used for primary inference. Unrarefied alpha diversity was checked using log-library-depth and Good’s-coverage adjustment and repeated rarefaction. For binary beta diversity and convergence, results were compared across no rare-feature filter, 5/2, 10/2, 20/2, 10/3 and an A/C-specific 10/2 filter. The 10/2 choice lies between the tested 5/2 (2,121 ASVs) and 20/2 (1,495 ASVs) thresholds. As an additional sensitivity analysis, rarefaction was repeated 200 times at 500 reads per sample, below the minimum sequencing depth of 587 reads across the 320 Contact–No Contact fish–tissue profiles, thereby preserving the complete dyadic design. All tissue-specific Contact-minus-No Contact convergence estimates retained their direction across filtering strategies and repeated rarefaction.

Blank10 versus Blank5 did not alter the skin alpha-diversity values. Complete filtering and rarefaction sensitivity results for Figs. 1–3 are supplied in the ESM.

### Alpha-diversity analysis

Chao1 richness, Shannon diversity and evenness were calculated for eligible fish and water samples. Figure 1 compares CV and MP females to match sex and biological role. The Lab model across tissues included a random intercept for fish because four tissues were sampled per individual. Garden and Cross models retained fish identity for repeated CV and MP skin measurements. Cross models also included reciprocal pairing direction and its interaction with perturbation. Analyses of all tissues, diversity metrics and water samples are reported in Supplementary Fig. S1 and the corresponding ESM files. Sex-adjusted models using all fish were treated as sensitivity analyses; the female-matched estimate remained primary. The separate baseline overview in Supplementary Fig. S1A,B includes conventional skin samples from both sexes (n = 80) and adjusts for sex. The baseline comparison restricted to the 40 females who subsequently entered the CV–MP phase is reported separately in the ESM.

### Community composition, dispersion and permutation design

Community composition was assessed using binary Sørensen–Dice dissimilarity^62^ and visualised by PCoA. PERMANOVA^63^ results included marginal R², pseudo-F and permutation p values. Permutations followed the level at which each predictor varied: whole dyads for Contact and reciprocal Cross direction, tissue profiles within dyads for tissue terms, male and female profiles within dyads for sex terms, and CV–MP labels within females for longitudinal Garden/Cross comparisons. Planned within-tissue tests used the corresponding biological blocks. Sensitivity analyses used Bray–Curtis dissimilarity with the same cleaned samples, ASV filter, model structures, permutation restrictions and multiple-testing rules. Data were not rarefied. Bray–Curtis analyses are reported in Supplementary Fig. S6C–E and the ESM BrayCurtis_sensitivity files.

Multivariate dispersion was assessed separately from community location using betadisper^64^ and distances to treatment-by-direction centroids. Dispersion results were considered alongside PERMANOVA, particularly for Cross skin, where perturbation was associated with both compositional and dispersion differences.

The pooled Contact/No Contact model compared experimental-origin stratum, tissue, sex and condition on a common descriptive scale. Contact was then tested separately in Lab, Garden and Cross using the appropriate experimental design. Cross models included reciprocal direction and relevant interactions. A second descriptive model, restricted to Cross, compared tissue, sex, reciprocal origin pairing and Contact. Reciprocal direction represented the female–male origin pairing rather than an individual-level origin effect. Pooled and Cross-only summaries were not combined into a sequential variance partition because they represented different populations and estimands. Full PERMANOVA and dispersion results are reported in Supplementary Figs. S2–S3 and the corresponding ESM files.

### Phylogenetic structure and ecological assembly

ASV sequences were aligned using DECIPHER^65^ and pairwise phylogenetic distances were estimated with the Jukes-Cantor (JC69) substitution model using phangorn^66^, and a neighbour-joining phylogenetic tree was reconstructed from the resulting distance matrix, finally polytomies were resolved with ape^67^. To test the habitat associated phylogenetic signal, counts were converted to relative abundances, and each ASV was represented by its average abundance profile across skin, gills, intestine, gonads and water. ASV habitat profiles were then normalised to unit sum, and Euclidean distances among profiles were compared with patristic distances using the Mantel correlogram in Vegan^68^ with 9,999 permutations and progressive Holm correction.

Ecological assembly processes were reconstructed following Stegen et al.^24^ in communities from Contact and No Contact tanks, using pctax R package v0.1.7^69^. Briefly, the ASV pools for the null model were defined separately based on the experimental context and tissue type, water samples were included only in the corresponding fish-water analyses. Subsequently, weighted β Nearest Taxon Index (βNTI) and abundance-based Raup-Crick Bray-Curtis (RCB) were calculated with 9,999 randomizations. Comparisons with βNTI > +2 or < -2 were classified as heterogeneous or homogeneous selection, respectively. For comparisons with |βNTI| ≤ 2, RCB > +0.95 indicated dispersal limitation and RCB < -0.95 homogenizing dispersal. All the remaining comparisons were considered undominated processes, which may include ecological drift together with weak selection, dispersal, and diversification.

Host-host analyses included tissue-matched comparisons between actual tank partners (40 tanks × 4 tissues; n = 160). Partner specificity was evaluated relative to non-partners matched for tissue and experimental-design characteristics. For fish-water analyses, each tissue sample from both fish was compared to the water sample from its tank (n = 320), and water specificity was tested against corresponding water samples from other tanks. Signed βNTI and log(|βNTI| + 0.001) were tested using linear mixed-effects models fitted by REML, with Treatment, Tissue, experimental-origin stratum and the Treatment × Tissue interaction as fixed effects and tank as a random intercept. Continuous RCB was analysed only for comparisons with |βNTI| ≤ 2. Partner and water specificity were evaluated using 9,999 restricted permutations at the tank level by comparing actual partners or own-tank water with their respective matched controls. Skin and gill were grouped as external tissues and intestine and gonad as internal tissues, and compartment differences in partner and water specificity were tested using paired tank-level permutations with Holm correction. Fish–water RCB was additionally analysed using a linear mixed-effects model including Treatment, Compartment, Sex, experimental-origin stratum and the Treatment × Compartment interaction as fixed effects, with individual fish nested within tank as random intercepts.

### Partner-specific convergence and direct Contact contrasts

The independent unit was the dyad, identified by experiment, experimental-origin stratum, treatment and replicate. For dyad i and tissue t, absolute partner dissimilarity was the binary Sørensen–Dice distance between the focal female and her actual male partner, d(F_i, M_i). Partner-specific convergence was defined as

C_it = mean_j[d(F_i, M_j)] − d(F_i, M_i), where j indexes design-matched males from other replicates.

Reference males were restricted to the same treatment and experimental-origin stratum, excluding the focal replicate. Positive C_it indicates that a female was more similar to her actual partner than to the matched non-partner reference. Tests against zero used restricted label permutations. The eight tissue × treatment tests formed one Benjamini–Hochberg (BH) correction family.

Contact effects were tested directly between independent Contact and No Contact dyads, rather than inferred from differences in within-treatment significance. Treatment labels were permuted across whole dyads within the four experimental-origin strata. Confidence intervals used 9,999 bootstrap resamples of complete dyads within treatment × stratum, retaining all four tissues together. The overall contrast was the primary test; tissue-specific p values were adjusted as a four-test BH family. Absolute partner dissimilarity was a complementary outcome. Contact and No Contact dyads were not paired observations.

For the secondary compartment analysis, skin and gill represented external interfaces and gonad and intestine represented internal compartments. Outcomes were averaged across the two tissues within each dyad. Partner-specificity tests permuted male assignments within treatment and stratum, using the same assignment for both tissues; four compartment × treatment tests formed one BH family. Direct Contact effects were estimated for each compartment and outcome. The Contact × compartment interaction compared the within-dyad internal-minus-external difference between treatments. Two-sided tests used 99,999 treatment-label permutations within stratum, retaining both compartments together. Confidence intervals were 95% percentile intervals from 19,999 dyad-level bootstrap resamples within treatment × stratum. For the Contact × compartment claim in Fig. 3, the prespecified six-test compartment family supplied the primary q value (q = 0.027 for absolute distance); the two-interaction correction (q = 0.009 for that term) was retained as a sensitivity. Simple compartment contrasts and within-condition random-pair tests answer separate questions and were not used to infer a treatment interaction. A mixed-model sensitivity analysis retained tissue × stratum fixed effects and a dyad random intercept, testing the additional Contact × compartment term by a maximum-likelihood likelihood-ratio test. Full results are provided in the ESM convergence workbook and Figure 3 statistical files.

### Source tracking and source-informed candidate classes

Source contributions were estimated with FEAST^25^, which represents a recipient community as a mixture of sampled sources and an unknown fraction. Candidate sources were the partner before contact, matched tank water and the recipient’s pre-contact community or a design-matched proxy. The unknown fraction was estimated by the model; it was not a fourth sampled source. True individual skin baselines were available in Garden and Cross. In Lab, recipient-baseline proxies used same-origin CV samples for male recipients and same-origin MP samples for female recipients. Pooled organ-level proxies were assessed as a sensitivity analysis for non-skin Garden samples. Non-skin Cross source sets included partner and water sources but no recipient baseline. These source sets were analysed separately rather than treated as equivalent longitudinal measurements. Including recipient baselines or proxies helped distinguish pre-existing taxa from taxa compatible with partner or water sources. Candidate classification was restricted to combinations with the required source information: Lab proxy baselines for all four tissues and individual skin baselines for Garden and both Cross directions. Other source configurations were assessed separately. Because partners can seed tank water, estimated partner and water fractions were interpreted as source associations rather than definitive transfer routes.

For the 30 selected genus–tissue combinations in Fig. 4C, we examined directional endpoint-sharing events after applying the Blank10 filtering. We recorded whether each genus was detected in the partner before cohabitation, in matched tank water and in the receiver’s own baseline when available.

We assigned the displayed source context in this order: **partner prior** if partner detection coincided with more endpoint-sharing events under Contact than No Contact; otherwise **matched water** if detected there; otherwise **receiver baseline** if detected there without a positive Contact–No Contact sharing difference; otherwise **unresolved**. Within the partner-prior category, concurrent receiver-baseline detection is shown by two equal colour segments. Unresolved source context in Fig. 4C is distinct from FEAST’s unknown community fraction in Fig. 4A,B.

Anatomical differences in FEAST fractions were analysed separately from candidate-taxon classification. The primary analysis used Lab, where all four tissues shared the same proxy-baseline design. For each of 10 Contact or No Contact dyads, estimates for the two recipient directions were averaged to obtain one source profile per tissue. Partner-prior, water, recipient-baseline and unknown fractions were treated as a four-part centred log-ratio (CLR) composition after zero replacement. Tissue and external-versus-internal effects were tested using 9,999 within-dyad permutations. Source-specific contrasts used paired dyad-level estimates, dyad-level bootstrap intervals and BH correction across the four fractions. Garden and Cross were excluded from the primary anatomical test because source availability differed across tissues. Sensitivity analyses considered the broader source sets overall and within experimental-origin contexts, including reciprocal Cross comparisons. Non-skin Garden profiles used pooled baseline proxies; non-skin Cross profiles lacked a recipient baseline. Context comparisons were descriptive because experiment, environment and origin were linked by design.

Sensitivity analyses tested whether initial partner Sørensen–Dice dissimilarity predicted endpoint partner-source asymmetry or source fraction where baseline information was available. Models included Contact, tissue and experimental-origin group and were fitted to all eligible data, the Lab proxy subset, the broader skin subset and the Garden/Cross subset with individual baselines. Initial dissimilarity and its interaction with Contact were tested by comparing reduced and full models, with BH correction within the specified families. These analyses did not inform candidate selection. The source analysis was also repeated across all genera in the source matrix using the same eligibility, contamination and candidate-selection rules to check for omissions introduced by data joins or filtering. Source-fraction contrasts, source-set sensitivities and candidate-class tests are provided in Supplementary Table S4 and the corresponding ESM files.

### Taxonomy-inferred functional profiles

The matrix-specific Blank10 object was filtered using minTotal10/minPrev2, retaining 2,042 ASVs across 706 biological samples. ASVs were linked by genus to the Madin^70^ bacterial and archaeal pathway synthesis, which includes FAPROTAX^71^ annotations and other curated phenotype information. Ten functional groups were defined before modelling: aerobic chemoheterotrophy, fermentation, nitrogen transformations, sulfur transformations, one-carbon metabolism, phototrophy, hydrogen metabolism, aromatic-compound/hydrocarbon degradation, chitin degradation and iron/manganese respiration. Annotation-matching rules and contributing terms are provided with the source data. Functional abundances are taxonomy-based proxies, not measurements of genes, transcripts or metabolic activity.

For host tissues, the primary dataset contained 320 samples from 80 fish in 40 independent Contact/No Contact tanks. For each functional group, the response was log2[(function reads + 0.5)/ (library size + 1)]. Host models were fitted with nlme::lme using log2 relative function abundance ∼ Contact + tissue × experimental/origin stratum + sex, with random intercepts for fish nested within independent tank. Contact × tissue and Contact × stratum were tested in separate maximum-likelihood likelihood-ratio comparisons; coefficients and planned within-tissue contrasts were then estimated from restricted-maximum-likelihood fits using the nlme denominator degrees of freedom. These separate interaction models were not combined into a larger screening model. Stratum-level simple effects were defined in advance but interpreted only after an FDR-supported Contact × stratum interaction. Water was analysed separately using one endpoint sample per independent tank (40 samples) and a linear model with Contact and experimental/origin-associated water stratum.

For compartment summaries, skin and gill profiles were averaged within tank, as were gonad and intestine profiles. Contact effects and external-minus-internal contrasts were estimated with experimental-origin stratum adjustment and tank-clustered standard errors. Descriptive water-minus-host contrasts used profiles averaged within experiment × treatment × replicate blocks, comparing water with all host tissues, each compartment and each tissue. In Cross, reciprocal dyads and origin-associated water samples were pooled within replicate because water labels did not unambiguously identify pairing direction. These comparisons could not separate biological differences from extraction protocol or matrix effects. A Contact coefficient tested whether each water-minus-host difference varied by treatment. BH correction was applied across the ten functions separately for each Contact, interaction, compartment, tissue, water and water-minus-host contrast, and across four stratum-specific effects within each function with a supported interaction. Estimates, 95% confidence intervals, p values and q values were retained.

Aromatic-compound/hydrocarbon degradation was examined further because it was the only function with a nominal pooled Contact association. Its pooled, compartment and tissue estimates were displayed together. CV and MP profiles were then averaged within experiment × origin strata to calculate baseline water-minus-host differences. Replicates were not paired outside Lab because their identifiers were not aligned across matrices. These four-stratum comparisons were descriptive. The 331 ASVs assigned to this function were aggregated by genus, and Contact-minus-No Contact relative-abundance contributions were calculated with equal weights for Lab, Garden and both Cross strata. These contributions were compared with the Figure 4 source classifications. Source dominance depended only on the relative frequency of FEAST water and partner-prior support, not the sign of the Contact effect. No ASV-level significance screen was applied, and raw genus contributions were not treated as an algebraic decomposition of the log-transformed model coefficient. Full models, annotation rules and source comparisons are provided in Supplementary Fig. S4 and the corresponding ESM files.

### Taxon abundance sharing and persistence

Contact-associated taxa and behaviour-associated taxa were screened independently. Contact/No Contact candidates were assessed using ANCOM-BC2, ALDEx2, DESeq2 at ASV level, MaAsLin2, corncob abundance and corncob variability models^72^ within Lab, Garden and Cross and across settings^73–76^. The screen supplied exploratory support for candidate nomination and annotation. Corncob variability tested heterogeneity among fish and was interpreted separately from mean-abundance changes. Because these methods differed in covariate adjustment and biological unit, agreement was not treated as independent replication or required for nomination. Taxa nominated by these screens or by partner-sharing, convergence or behavioural evidence entered source-context follow-up only when endpoint sharing survived Blank10 filtering and matched pre-contact source profiles were available. Detailed eligibility rules and results are in the Supplementary Methods and ESM candidate-lineage tables. Whole-community FEAST used all eligible ASVs, irrespective of taxon nomination (Supplementary Fig. S6A,B).

The behaviour-first screen included genera detected in at least eight of the 40 Contact fish within a tissue, irrespective of Contact/No Contact results. It comprised 145 genus–tissue combinations. Counts were transformed to CLR values across eligible genera within tissue using a 0.5-count pseudocount, and partner CLR values were averaged within dyad. Each index was tested against a reduced model containing experimental/origin stratum, using a two-sided t statistic and 99,999 within-stratum permutations of the residualized predictor; BH correction covered all 290 genus–tissue–index tests in this behaviour-first family. Log(1 + percentage), rank-transformed CLR and dyad-level detection were sensitivity outcomes.

An anatomical sensitivity analysis used a common genus reference across tissues, comprising genera that met the eight-fish prevalence threshold in at least one tissue. A genus entered a compartment mean only if it met the threshold in both tissues, and an internal-minus-external contrast only if it met the threshold in all four tissues. This analysis was separate from the primary screen using tissue-specific CLR references.

Genus-level sharing indicated whether actual partners shared at least one ASV assigned to that genus. Excess sharing was the actual-partner indicator minus the mean indicator for four alternative males within the stratum. Joint absence counted as zero sharing. Analyses used taxonomically cleaned Blank10 counts without rare-feature filtering and required at least four sharing and four non-sharing dyads. They assessed ASV sharing, not strain-level transmission.

Persistence analyses included 15 Garden/Cross females with individual MP and final Contact skin samples; ten formed the Cross-only subset. Outcomes were the fraction of baseline ASVs retained, the fraction of endpoint ASVs present at baseline, MP-to-endpoint Sørensen–Dice dissimilarity and changes in three alpha-diversity metrics. Predictors were fitted separately with stratum adjustment, with BH correction across six outcomes × predictors within each analysis population and family. These outcomes described persistence and change rather than partner acquisition. Only one independent dyad contained a blank-robust partner-source candidate, precluding a general regression of that endpoint on behaviour.

Two source-informed behavioural analyses were performed separately. First, the 43 candidate rows underlying Figure 4 and Supplementary Fig. S6 were assessed without selection on behaviour: 30 FEAST-eligible rows and 13 Contact-enriched rows without eligible FEAST comparisons. Common-reference CLR, percentage abundance, actual-partner sharing and excess sharing were analysed where estimable. Of 172 candidate–metric combinations, 114 were estimable, yielding 8,664 context-specific tests after design exclusions. Non-estimable combinations were retained in the output. Second, directional source-event counts and FEAST fractions were related to behaviour at dyad level. Event counts were log(1 + count)-transformed and analysed at overall, compartment and tissue levels using restricted permutations. Proxy and individual-baseline fractions were not pooled. The primary individual-baseline analysis used skin from 15 Garden/Cross dyads. For each source fraction, the common slope, Garden-versus-Cross interaction and separate exact slopes formed one correction family; correction across all four fractions was a sensitivity. Fraction analyses were repeated using arcsine-square-root and boundary-adjusted logit transformations.

*Cetobacterium* was assessed as a behaviour-associated abundance candidate, separately from the Figure 4 source-event candidates. Endpoint intestinal relative abundance was calculated from the 15 *Cetobacterium* ASVs in the Blank10 object for Contact and No Contact fish. Values were averaged within dyad. Treatment labels were permuted within the four strata, confidence intervals used dyad-level bootstrap resampling, and detection was compared by Fisher’s exact test. Following support in the 290-test genus screen, the eight behavioural components were tested in separate four-component frequency and duration families. Sensitivities used CLR, rank-transformed CLR, detection and log(1 + percentage), with stratum adjustment, additional activity adjustment and leave-one-dyad-out analyses. The all-genus source analysis considered 46 *Cetobacterium*-assigned ASVs across 140 eligible source sets and found no set in which both endpoint partners were positive. To assess the likely species identity of the ASV driving the intestinal behavioural association, its representative sequence was queried against the NCBI 16S ribosomal RNA database using BLASTn (megablast, default parameters). The best hit was *Cetobacterium somerae*, with 99.77% nucleotide identity over 427 aligned bp (100% query coverage).

### Behavioural differences among experimental contexts

Behavioural data were reconciled with sample metadata and biological partner identities. The microbiome-linked analysis comprised 20 Contact dyads, with five dyads in each of four experimental/origin strata: Lab, Garden and the two reciprocal Cross directions. Twelve social measurements described event frequency, mean bout duration and cumulative duration for four behavioural categories: proximity, body contact, and same- and opposite-direction side-by-side behaviour. Dyadic event measurements stored on a focal-sex row were used once; body-contact measurements available for both partners were averaged within each dyad. The inferential analysis began with two prespecified aggregate indices: frequency and duration of interactions. The duration index was the equal-weight mean of standardised log(1 + cumulative duration) values for the four behaviours; the frequency index was constructed identically from their event frequencies. Each index was then standardised across the 20 dyads. These composite scores do not represent sums of unique contact events or non-overlapping seconds.

Each aggregate behavioural index was compared across the four experimental-origin strata using 99,999 whole-dyad permutations. The two index tests formed the primary correction family. Raw-component and rank-based comparisons, including an exact comparison between reciprocal Cross directions, were sensitivity analyses. These tests assessed differences in behaviour among contexts, separately from associations with microbiome outcomes.

### Behavioural associations with diversity composition and convergence

Analyses followed an aggregate-first hierarchy. Each standardised behavioural index was added separately to a model containing experimental-origin stratum. Scalar outcomes were log(1 + Chao1), Shannon diversity, evenness, absolute partner similarity and partner-specific convergence, each summarised once per dyad. Permutation p values and BH-adjusted q values were reported. Anatomical and component-level follow-ups were performed only after support at the aggregate level.

Convergence outcomes were actual-partner Sørensen–Dice dissimilarity and its difference from the focal female’s mean dissimilarity to the four alternative males in the same treatment, tissue and stratum. For presentation, absolute dissimilarity was sign-reversed so that positive slopes indicated greater similarity; partner-specific convergence already had this orientation. Scalar tests used within-stratum residual permutations. Confidence intervals based on the t distribution summarised effect sizes and were not inversions of the permutation tests. Tissue-level mixed models and individual-behaviour screens were retained as sensitivity analyses. Community-composition models used binary Sørensen–Dice distances after Blank10 and minTotal10/minPrev2 filtering. The pooled PERMANOVA adjusted for tissue × stratum and sex. An aggregate association was followed by an external-versus-internal interaction, compartment estimates and tissue-specific estimates. Tests used 4,999 permutations of whole dyads within stratum, preserving sex and tissue positions. After support for the intestinal frequency index, the four frequency components were tested as one family. These models assessed community associations, not transfer mechanisms.

Correction families followed the analysis hierarchy: two indices within each endpoint; two compartment or four tissue estimates within a supported anatomical follow-up; and four components within the supported intestinal-frequency analysis. Compartment-interaction tests were corrected across the two indices. Adjustments for activity and sequencing depth, raw-component analyses, alternative transformations and leave-one-dyad-out analyses were sensitivity checks.

Figure 5 reports incremental partial R² for scalar outcomes and marginal PERMANOVA R² for composition, beyond adjustment for the four experimental-origin strata. Analyses of the full set of 12 measures, setting-specific models, mixed models and joint-predictor models were treated as sensitivities. The full hierarchy, including unsupported associations, is reported in Supplementary Fig. S5 and the corresponding ESM files.

Among the 15 Garden/Cross Contact dyads with individual pre-contact skin samples, we tested whether initial partner similarity predicted final absolute similarity or convergence, and whether behavioural indices added explanatory information after adjustment for stratum and initial similarity. These analyses excluded proxy baselines and used dyad-level permutations and predictor-family correction.

### Microbiome similarity in the two-female Contact treatment

The two-female treatment was analysed only in Lab. The primary response was mean male–female convergence, [C(M,F₁) + C(M,F₂)]/2, giving one value per tank and tissue. The model included Treatment and Tissue as fixed effects and tank as a random intercept. Planned contrasts compared two-female Contact with one-female Contact and No Contact. Whole-group similarity was the negative mean of within-group Sørensen–Dice distances: one male–female distance in one-female treatments and all three pairwise distances in two-female tanks. Female–female convergence compared the two tank-mates with design-matched females from other tanks.

A pair-type model retained male–female and female–female pairs without treating pairs from the same tank as independent. Convergence was modelled as PairType × Tissue, with tank and pair nested within tank as random effects. The tank-level contrast was Δ = C(F₁,F₂) − mean[C(M,F₁), C(M,F₂)], where positive values indicate greater female–female convergence. Inference and bootstrap resampling used tanks as independent units.

### Behaviour in the two-female Contact treatment

Behavioural measures were compared between Contact tanks containing one versus two females in the Lab experiment (five tanks per group). Measurements from three sessions were averaged within tank. Male focal measurements, mean female focal measurements and per-fish means were analysed separately; per-fish means required measurements for both sexes. Exact tests enumerated all 252 allocations of five tanks per group, with BH correction across 13 comparisons. Behavioural females were not linked individually to microbiome samples. Focal contact measures did not necessarily identify the interaction partner, and proximity was unavailable in the two-female treatment. Reported values are per-session summaries, not per-minute rates. Female asymmetry within a session was |x₁ − x₂|/(x₁ + x₂), where defined, and was averaged across sessions. This measure is invariant to exchanging female labels and does not measure temporal partner switching. Full results are reported in Supplementary Fig. S3C–F and ESM S3.

### Statistics and reproducibility

Multiple-testing corrections were applied to defined scientific families rather than across all study analyses. Examples included four tissue contrasts, eight tissue × treatment partner-specificity tests and specified behavioural families. Both p and adjusted q values were reported. Interpretation considered effect sizes, 95% confidence intervals, the independent biological unit and the design-specific contrast. Associations supported only before correction were treated as exploratory.

Every panel is accompanied by its exact machine-readable statistics and source data in the submission data package. These files retain effect sizes, sample sizes, permutation or model p values, the declared BH family and q values, including unsupported and non-estimable tests. The Supplementary Information uses the same figure versions and captions as the separate submission-quality exports; archived exploratory screens are not treated as additional independent evidence. An analysis-to-output map, software inventory and computational-reproducibility checklist are supplied with the ESM.

## Ethics

Experimental procedures were approved by the Animal Welfare Committee of the University of Padua and conducted under permit 57/2025-PR in accordance with applicable national requirements and Directive 2010/63/EU on the protection of animals used for scientific purposes.

## Data availability

Processed count data, the canonical phyloseq object, corrected metadata, figure source data, statistical tables and final R scripts are supplied in the ESM reproducibility package. Raw 16S amplicon reads are available from the NCBI Sequence Read Archive (SRA) under BioProject accession PRJNA1566680; individual sample accessions are listed in [SraRunTable_PoeciliareticulataMicrobiome.csv]. Data available from the following link: https://www.ncbi.nlm.nih.gov/bioproject/PRJNA1566680.

## Code availability

R scripts reproducing all analyses and figures are available in the Electronic Supplementary Material (ESM).

## Acknowledgements

The authors thank the technical staff of the poeciliid rearing facilities at the Department of Biology, University of Padova.

## Funding

This research was supported by European Union Horizon-MSCA-2024 (no. 101208848) awarded to M.G. and by the Italian Ministry of University and Research under the PRIN 2022 funding scheme (no. 2022Z88RK4) awarded to M.E.M.

## Author contributions

M.E.M. conceived and supervised the study; M.G., D.P. and A.D. designed and performed the experiments; M.G., D.P., L.D. and A.K. analysed the data; C.G., E.B. and M.F. contributed to data analysis and interpretation; M.G., D.P. and M.E.M. wrote the manuscript with input from all authors.

## Competing interests

The authors declare no competing interests.

## Notes

### Competing Interest Statement

The authors have declared no competing interest.

## References

1. Doni, L., Trinanes, J., Bosi, E., Vezzulli, L. & Martinez-Urtaza, J. Deciphering the hidden ecology and connectivity of Vibrio in the oceans. Nat. Commun. 17, 4707 (2026). 10.1038/s41467-026-71231-3

2. McFall-Ngai, M., et al. Animals in a bacterial world, a new imperative for the life sciences. Proc. Natl Acad. Sci. USA 110, 3229–3236 (2013). 10.1073/pnas.1218525110

3. Griffiths, J. A., Nirmalkar, K., Wu, W.-L., Krajmalnik-Brown, R. & Mazmanian, S. K. The gut microbiome shapes social behaviour across animal species. Nat. Rev. Microbiol. 24, 328–343 (2026). 10.1038/s41579-025-01262-y

4. Nemergut, D. R. et al. Patterns and processes of microbial community assembly. Microbiol. Mol. Biol. Rev. 77, 342–356 (2013). 10.1128/MMBR.00051-12

5. Sarkar, A. et al. Microbial transmission in the social microbiome and host health and disease. Cell 187, 17–43 (2024). 10.1016/j.cell.2023.12.014

6. Heidrich, V., Valles-Colomer, M. & Segata, N. Human microbiome acquisition and transmission. Nat. Rev. Microbiol. 23, 568–584 (2025). 10.1038/s41579-025-01166-x

7. Tung, J. et al. Social networks predict gut microbiome composition in wild baboons. eLife 4, e05224 (2015). 10.7554/eLife.05224

8. Moeller, A. H. et al. Social behavior shapes the chimpanzee pan-microbiome. Sci. Adv. 2, e1500997 (2016). 10.1126/sciadv.1500997

9. Valles-Colomer, M. et al. The person-to-person transmission landscape of the gut and oral microbiomes. Nature 614, 125–135 (2023). 10.1038/s41586-022-05620-1

10. Heidrich, V., et al. Strain transmission links human microbiomes along the oral–gut axis and across cohabiting individuals. Cell Press Blue 1, 100034 (2026). 10.1016/j.cpblue.2026.100034

11. Ross, A. A., Doxey, A. C. & Neufeld, J. D. The skin microbiome of cohabiting couples. mSystems 2, e00043–17 (2017). 10.1128/mSystems.00043-17

12. Song, S. J. et al. Cohabiting family members share microbiota with one another and with their dogs. eLife 2, e00458 (2013). 10.7554/eLife.00458

13. Ricci, L. et al. Baby-to-baby strain transmission shapes the developing gut microbiome. Nature 651, 191–200 (2026). 10.1038/s41586-025-09983-z

14. Lax, S. et al. Longitudinal analysis of microbial interaction between humans and the indoor environment. Science 345, 1048–1052 (2014). 10.1126/science.1254529

15. Raulo, A. et al. Social and environmental transmission spread different sets of gut microbes in wild mice. *Nat*. Ecol. Evol. 8, 972–985 (2024). 10.1038/s41559-024-02381-0

16. Sarkar, A. et al. Microbial transmission in animal social networks and the social microbiome. *Nat*. Ecol. Evol. 4, 1020–1035 (2020). 10.1038/s41559-020-1220-8

17. Debray, R., Tung, J. & Archie, E. A. Ecology and evolution of the social microbiome. Annu. Rev. Ecol. Evol. Syst. 55, 89–114 (2024). 10.1146/annurev-ecolsys-102622-030749

18. Powell, J. E., Martinson, V. G., Urban-Mead, K. & Moran, N. A. Routes of acquisition of the gut microbiota of the honey bee Apis mellifera. Appl. Environ. Microbiol. 80, 7378–7387 (2014). 10.1128/AEM.01861-14

19. Anderson, K. E., Ricigliano, V. A., Copeland, D. C., Mott, B. M. & Maes, P. Social interaction is unnecessary for hindgut microbiome transmission in honey bees: the effect of diet and social exposure on tissue-specific microbiome assembly. Microb. Ecol. 85, 1498–1513 (2023). 10.1007/s00248-022-02025-5

20. Yarlagadda, K., Razik, I., Malhi, R. S. & Carter, G. G. Social convergence of gut microbiomes in vampire bats. Biol. Lett. 17, 20210389 (2021). 10.1098/rsbl.2021.0389

21. Minich, J. J. et al. Host biology, ecology and the environment influence microbial biomass and diversity in 101 marine fish species. Nat. Commun. 13, 6978 (2022). 10.1038/s41467-022-34557-2

22. Wilson, A. D. M. et al. Dynamic social networks in guppies (Poecilia reticulata). Behav. Ecol. Sociobiol. 68, 915–925 (2014). 10.1007/s00265-014-1704-0

23. Fox, J. A. et al. Insights into adaptive behavioural plasticity from the guppy model system. Proc. R. Soc. B 291, 20232625 (2024). 10.1098/rspb.2023.2625

24. Stegen, J. C. et al. Quantifying community assembly processes and identifying features that impose them. ISME J. 7, 2069–2079 (2013). 10.1038/ismej.2013.93

25. Shenhav, L. et al. FEAST: fast expectation-maximization for microbial source tracking. Nat. Methods 16, 627–632 (2019). 10.1038/s41592-019-0431-x

26. White, J. et al. Sexually transmitted bacteria affect female cloacal assemblages in a wild bird. Ecol. Lett. 13, 1515–1524 (2010). 10.1111/j.1461-0248.2010.01542.x

27. Rowe, M., Veerus, L., Trosvik, P., Buckling, A. & Pizzari, T. The reproductive microbiome: an emerging driver of sexual selection, sexual conflict, mating systems, and reproductive isolation. Trends Ecol. Evol. 35, 220–234 (2020). 10.1016/j.tree.2019.11.004

28. Burns, A. R., et al. Interhost dispersal alters microbiome assembly and can overwhelm host innate immunity in an experimental zebrafish model. Proc. Natl Acad. Sci. USA 114, 11181–11186 (2017). 10.1073/pnas.1702511114

29. Robinson, C. D. et al. Experimental bacterial adaptation to the zebrafish gut reveals a primary role for immigration. PLoS Biol. 16, e2006893 (2018). 10.1371/journal.pbio.2006893

30. Sylvain, F.-É. et al. Fish skin and gut microbiomes show contrasting signatures of host species and habitat. Appl. Environ. Microbiol. 86, e00789–20 (2020). 10.1128/AEM.00789-20

31. Ruiz, A., Sanahuja, I., Torrecillas, S. & Gisbert, E. Anatomical site and environmental exposure differentially shape the microbiota across mucosal tissues in rainbow trout (Oncorhynchus mykiss). Sci. Rep. 15, 25653 (2025). 10.1038/s41598-025-11426-8

32. Mazel, F., Guisan, A. & Parfrey, L. W. Transmission mode and dispersal traits correlate with host specificity in mammalian gut microbes. Mol. Ecol. 33, e16862 (2024). 10.1111/mec.16862

33. Lietuvninkas, H. B., Chervonsky, A. & Golovkina, T. Cohousing or cross-fostering followed by cohousing does not normalize the microbiomes of genetically distinct adult mice. Cell Rep. 44, 116402 (2025). 10.1016/j.celrep.2025.116402

34. Jin, X. et al. Host hybridization dominates over cohabitation in affecting gut microbiota of intrageneric hybrid Takifugu pufferfish. mSystems 8, e01181–22 (2023). 10.1128/msystems.01181-22

35. Sullam, K. E. et al. Divergence across diet, time and populations rules out parallel evolution in the gut microbiomes of Trinidadian guppies. ISME J. 9, 1508–1522 (2015). 10.1038/ismej.2014.231

36. Gasparini, C., Devigili, A. & Pilastro, A. Cross-generational effects of sexual harassment on female fitness in the guppy. Evolution 66, 532–543 (2012). 10.1111/j.1558-5646.2011.01455.x

37. Boutin, S., Bernatchez, L., Audet, C. & Derôme, N. Network analysis highlights complex interactions between pathogen, host and commensal microbiota. PLoS ONE 8, e84772 (2013). 10.1371/journal.pone.0084772

38. Varela, J. L., Nikouli, E., Medina, A., Papaspyrou, S. & Kormas, K. The gills and skin microbiota of five pelagic fish species from the Atlantic Ocean. Int. Microbiol. 28, 95–105 (2025). 10.1007/s10123-024-00524-8

39. Petersen, J. F. et al. Diversity and physiology of abundant Rhodoferax species in global wastewater treatment systems. Syst. Appl. Microbiol. 48, 126574 (2025). 10.1016/j.syapm.2024.126574

40. Kämpfer, P. et al. Hydrogenophaga defluvii sp. nov. and Hydrogenophaga atypica sp. nov., isolated from activated sludge. Int. J. Syst. Evol. Microbiol. 55, 341–344 (2005). 10.1099/ijs.0.03041-0

41. Hoefman, S. et al. Methyloparacoccus murrellii gen. nov., sp. nov., a methanotroph isolated from pond water. Int. J. Syst. Evol. Microbiol. 64, 2100–2107 (2014). 10.1099/ijs.0.057760-0

42. Neupane, S., Ghosh, A., Gunther, S., Martin, K. & Zurek, L. Culicoidibacter larvae gen. nov., sp. nov., from the gastrointestinal tract of the biting midge (Culicoides sonorensis) larva, belongs to a novel lineage Culicoidibacteraceae fam. nov., Culicoidibacterales ord. nov. and Culicoidibacteria classis nov. of the phylum Firmicutes. Int. J. Syst. Evol. Microbiol. 70, 6482–6490 (2020). 10.1099/ijsem.0.004543

43. Brown, S. P., Cornforth, D. M. & Mideo, N. Evolution of virulence in opportunistic pathogens: generalism, plasticity, and control. Trends Microbiol. 20, 336–342 (2012). 10.1016/j.tim.2012.04.005

44. Whipps, C. M., Lieggi, C. & Wagner, R. Mycobacteriosis in zebrafish colonies. ILAR J. 53, 95–105 (2012). 10.1093/ilar.53.2.95

45. Moeller, A. H., Suzuki, T. A., Phifer-Rixey, M. & Nachman, M. W. Transmission modes of the mammalian gut microbiota. Science 362, 453–457 (2018). 10.1126/science.aat7164

46. Petrullo, L. et al. Social microbial transmission in a solitary mammal. Ecol. Lett. 28, e70186 (2025). 10.1111/ele.70186

47. Balasubramaniam, K. et al. Social behaviour drives gut microbiome community assembly among wild long-tailed macaques (Macaca fascicularis) in Thailand. Ecol. Evol. 16, e74612 (2026). 10.1002/ece3.74612

48. Qi, X. et al. Vitamin B12 produced by Cetobacterium somerae improves host resistance against pathogen infection through strengthening the interactions within gut microbiota. Microbiome 11, 135 (2023). 10.1186/s40168-023-01574-2

49. Zhou, N., Liu, J., Zhang, X., Xiao, G. & Zhang, M. Vitamin K2 emerges as the key mediator: Cetobacterium somerae ZNN-1 increases muscle protein deposition and improves liver health in Nile tilapia (Oreochromis niloticus). J. Anim. Sci. Biotechnol. 17, 64 (2026). 10.1186/s40104-026-01379-x

50. Adisornprasert, Y. et al. Comparative assessment of post-transport disease susceptibility in Asian seabass (Lates calcarifer): associations with oxidative stress, immune responses, gut microbiota, and tissue pathology. Comp. Biochem. Physiol. Part D Genomics Proteomics 60, 101961 (2026). 10.1016/j.cbd.2026.101961

51. Wang, W. et al. Postbiotics derived from Cetobacterium somerae increase growth, gut health, and disease resistance in turbot (Scophthalmus maximus L.). Probiotics Antimicrob. Proteins 18, 6861–6877 (2026). 10.1007/s12602-025-10900-z

52. Costello, E. K., Stagaman, K., Dethlefsen, L., Bohannan, B. J. M. & Relman, D. A. The application of ecological theory toward an understanding of the human microbiome. Science 336, 1255–1262 (2012). 10.1126/science.1224203

53. Leibold, M. A. et al. The metacommunity concept: a framework for multi-scale community ecology. Ecol. Lett. 7, 601–613 (2004). 10.1111/j.1461-0248.2004.00608.x

54. Vellend, M. Conceptual synthesis in community ecology. Q. Rev. Biol. 85, 183–206 (2010). 10.1086/652373

55. Miller, E. T., Svanbäck, R. & Bohannan, B. J. M. Microbiomes as metacommunities: understanding host-associated microbes through metacommunity ecology. Trends Ecol. Evol. 33, 926–935 (2018). 10.1016/j.tree.2018.09.002

56. Gasparini, C., Marino, I. A. M., Boschetto, C. & Pilastro, A. Effect of male age on sperm traits and sperm competition success in the guppy (Poecilia reticulata). J. Evol. Biol. 23, 124–135 (2010). 10.1111/j.1420-9101.2009.01889.x

57. Klindworth, A. et al. Evaluation of general 16S ribosomal RNA gene PCR primers for classical and next-generation sequencing-based diversity studies. Nucleic Acids Res. 41, e1 (2013). 10.1093/nar/gks808

58. Apprill, A., McNally, S., Parsons, R. & Weber, L. Minor revision to V4 region SSU rRNA 806R gene primer greatly increases detection of SAR11 bacterioplankton. Aquat. Microb. Ecol. 75, 129–137 (2015). 10.3354/ame01753

59. Callahan, B. J. et al. DADA2: high-resolution sample inference from Illumina amplicon data. Nat. Methods 13, 581–583 (2016). 10.1038/nmeth.3869

60. Quast, C. et al. The SILVA ribosomal RNA gene database project: improved data processing and web-based tools. Nucleic Acids Res. 41, D590–D596 (2013). 10.1093/nar/gks1219

61. McMurdie, P. J. & Holmes, S. phyloseq: an R package for reproducible interactive analysis and graphics of microbiome census data. PLoS ONE 8, e61217 (2013). 10.1371/journal.pone.0061217

62. Legendre, P. & De Cáceres, M. Beta diversity as the variance of community data: dissimilarity coefficients and partitioning. Ecol. Lett. 16, 951–963 (2013). 10.1111/ele.12141

63. Anderson, M. J. A new method for non-parametric multivariate analysis of variance. Austral Ecol. 26, 32–46 (2001). 10.1111/j.1442-9993.2001.01070.pp.x

64. Anderson, M. J. Distance-based tests for homogeneity of multivariate dispersions. Biometrics 62, 245–253 (2006). 10.1111/j.1541-0420.2005.00440.x

65. Wright, E. S. Using DECIPHER v2.0 to analyze big biological sequence data in R. R J. 8, 352 (2016). 10.32614/RJ-2016-025

66. Schliep, K. P. phangorn: phylogenetic analysis in R. Bioinformatics 27, 592–593 (2011). 10.1093/bioinformatics/btq706

67. Paradis, E. & Schliep, K. ape 5.0: an environment for modern phylogenetics and evolutionary analyses in R. Bioinformatics 35, 526–528 (2019). 10.1093/bioinformatics/bty633

68. Oksanen, J. et al. vegan: Community Ecology Package. R package version 2.4-4 (CRAN, 2017). https://CRAN.R-project.org/package=vegan

69. Peng, C. & Jiang, C. pctax: Professional Comprehensive Microbiome Data Analysis Pipeline. R package version 0.1.7 (CRAN, 2023). https://CRAN.R-project.org/package=pctax

70. Madin, J. S. et al. A synthesis of bacterial and archaeal phenotypic trait data. Sci. Data 7, 170 (2020). 10.1038/s41597-020-0497-4

71. Louca, S., Parfrey, L. W. & Doebeli, M. Decoupling function and taxonomy in the global ocean microbiome. Science 353, 1272–1277 (2016). 10.1126/science.aaf4507

72. Martin, B. D., Witten, D. & Willis, A. D. Modeling microbial abundances and dysbiosis with beta-binomial regression. Ann. Appl. Stat. 14, 94–115 (2020). 10.1214/19-AOAS1283

73. Lin, H. & Peddada, S. D. Multigroup analysis of compositions of microbiomes with covariate adjustments and repeated measures. Nat. Methods 21, 83–91 (2024). 10.1038/s41592-023-02092-7

74. Gloor, G. B., Nixon, M. P. & Silverman, J. D. Explicit scale simulation for analysis of RNA-sequencing count data with ALDEx2. NAR Genom. Bioinform. 7, lqaf108 (2025). 10.1093/nargab/lqaf108

75. Love, M. I., Huber, W. & Anders, S. Moderated estimation of fold change and dispersion for RNA-seq data with DESeq2. Genome Biol. 15, 550 (2014). 10.1186/s13059-014-0550-8

76. Mallick, H. et al. Multivariable association discovery in population-scale meta-omics studies. PLoS Comput. Biol. 17, e1009442 (2021). 10.1371/journal.pcbi.1009442

