## Supplementary Material for "Shared environment, direct contact and social behaviour differentially shape microbiome similarity between partners across body compartments"

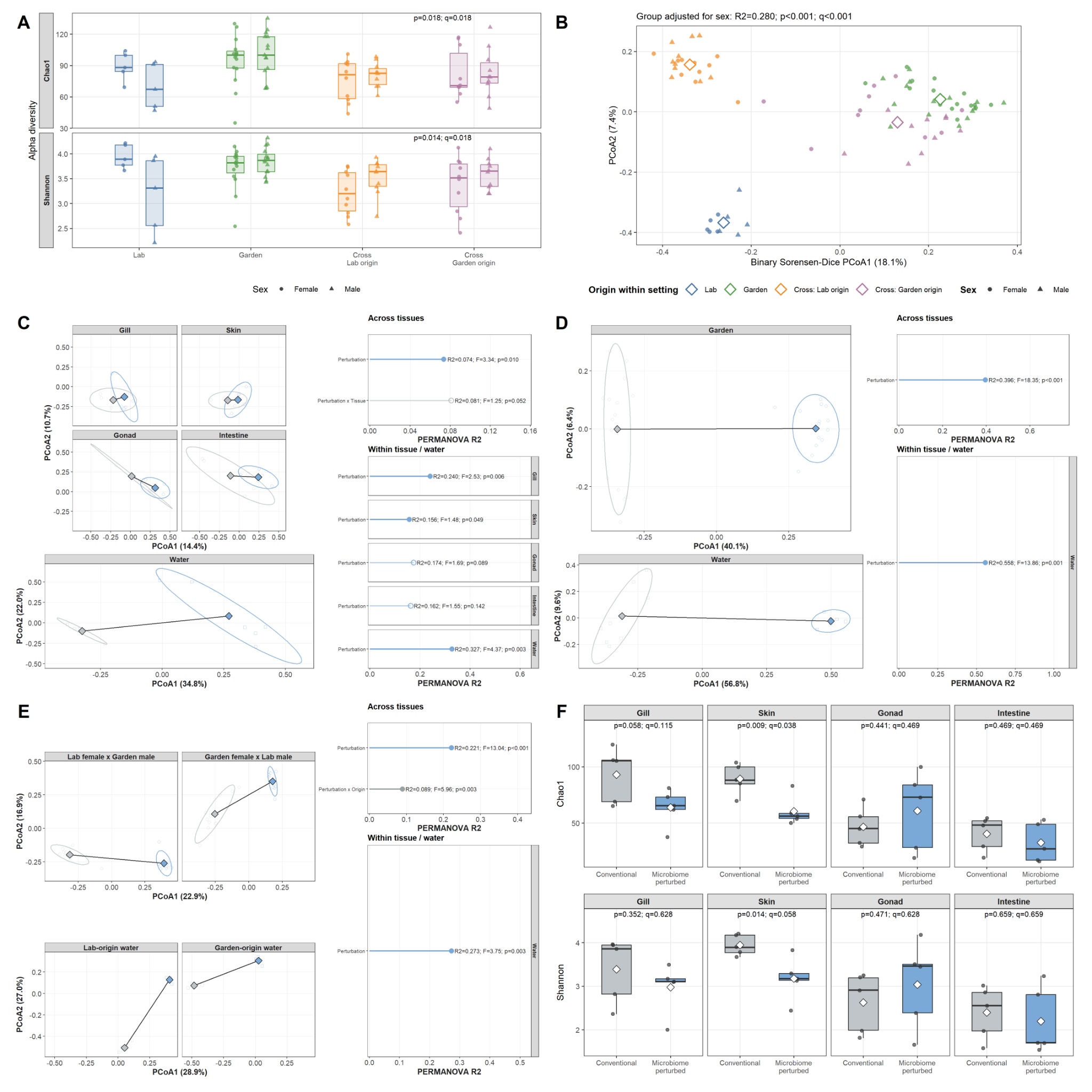

**Supplementary Figure S1. Baseline differences and responses to microbiome perturbation. A,** Chao1 richness and Shannon diversity of conventional (CV) skin from 80 fish of both sexes: Lab, n = 10; Garden, n = 30; Cross Lab-origin, n = 20; and Cross Garden-origin, n = 20. Each group contains equal numbers of females and males, classified by each fish’s own origin within the experimental setting. Circles and triangles denote females and males, respectively; boxes show medians and interquartile ranges and points represent fish. Labels give the sex-adjusted group tests and their Benjamini–Hochberg (BH) q values across the two diversity indices. **B**, Principal coordinates analysis (PCoA) of binary Sørensen–Dice dissimilarities among the same 80 conventional skin samples; large diamonds indicate group centroids. The sex-adjusted group model gave R² = 0.280, p = 0.0001 and BH q = 0.0002. Group dispersion also differed (PERMDISP p = 0.0022). The corresponding female-only baseline model, grouped by subsequent pairing stratum, is reported separately in ESM S1 (n = 40; R² = 0.312, q = 0.0004). **C–E,** **CV versus** microbiome-perturbed (MP) community composition in Lab (**C;** 40 tissue profiles from 10 independently sampled females), Garden (**D;** 30 repeated skin profiles from 15 females) and Cross (**E;** 40 repeated skin profiles from 20 females). Grey and blue indicate CV and MP, respectively; diamonds mark centroids, and connecting lines indicate centroid shifts. Water ordinations and tests are shown separately. Adjacent plots report PERMANOVA R², pseudo-F and raw p values for the indicated terms; these p values should not be interpreted as BH-adjusted support. **F,** Chao1 richness and Shannon diversity across the four Lab tissues**,** with five CV and five MP females per tissue. Boxes show medians and interquartile ranges, points represent samples and white diamonds indicate means. Lab CV and MP groups comprise different fish; Garden and Cross skin comparisons use repeated measurements of the same fish. Complete model specifications, correction families, post hoc comparisons and dispersion tests are provided in the ESM S1 tables.

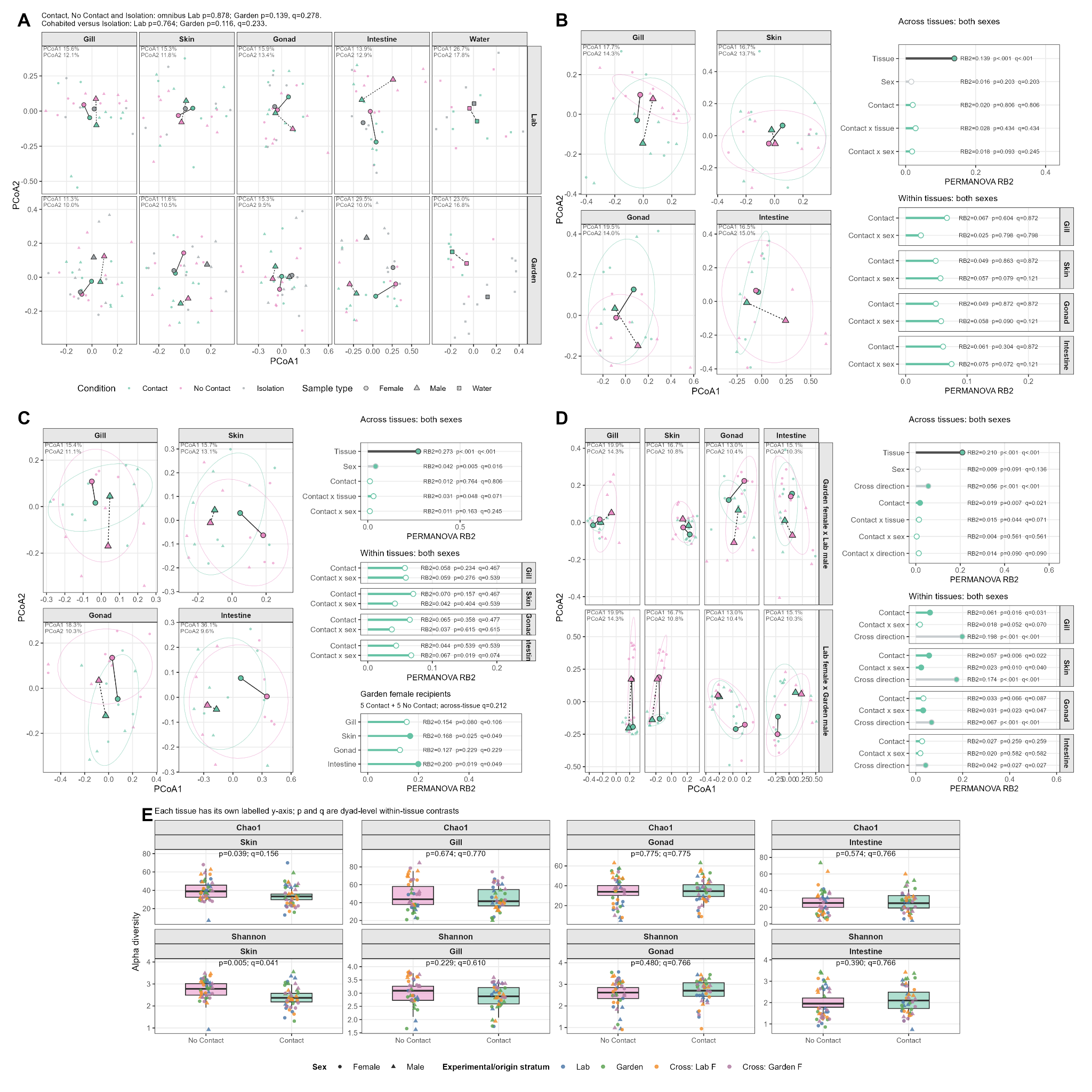

**Supplementary Figure S2. Community composition and alpha diversity during social exposure. A,** Binary Sørensen–Dice PCoA for Contact, No Contact and Isolation in Lab and Garden (220 fish–tissue profiles and 35 water samples). Water is displayed separately; Isolation is a distinct experimental condition. **B–D**, Contact versus No Contact composition in Lab (**B**), Garden (**C**) and reciprocal Cross pairings (**D**), comprising 10, 10 and 20 independent dyads, respectively (80 fish and 320 tissue profiles in total). Small symbols represent samples and large symbols indicate group centroids; circles, triangles and squares denote females, males and water samples, respectively. Colours distinguish treatments. Adjacent plots report PERMANOVA R² and raw p and BH-adjusted q values for the specified model terms. Panel C additionally shows female-recipient tissue contrasts in Garden (five Contact and five No Contact females); these are distinct from the combined-sex tests. **E**, Chao1 richness and Shannon diversity in the same 80 fish, shown separately by tissue and treatment. Points represent individual fish, with shape indicating sex and colour indicating experimental/origin stratum. Boxes show medians and interquartile ranges; inference uses dyad-level treatment comparisons. These combined-sex results differ from the female-only skin analyses in main Fig. 2C,D and the Supplementary Results. Full model terms, permutation restrictions, correction families and tissue contrasts are provided in the ESM S2 tables.

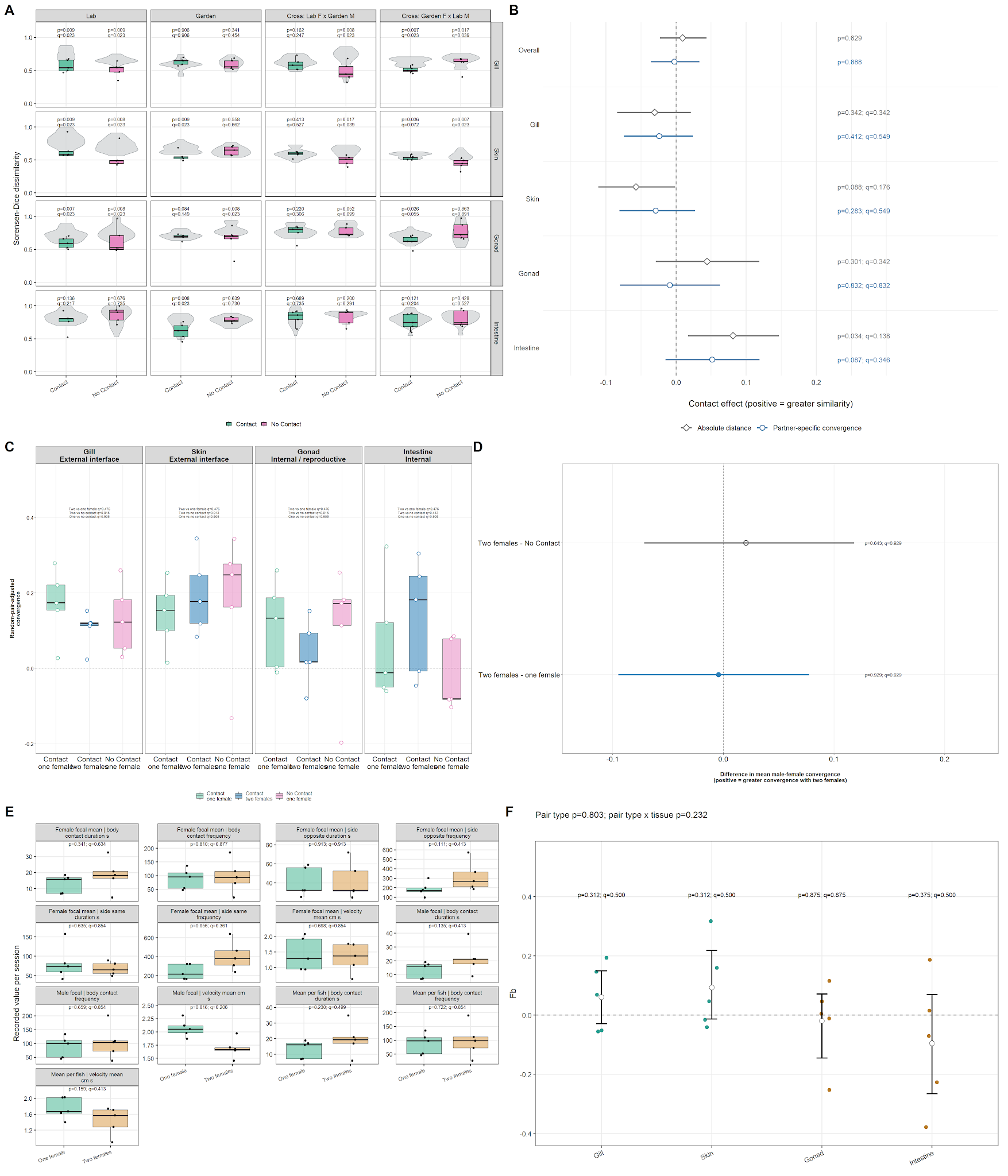

**Supplementary Figure S3. Partner similarity and the two-female Contact extension. A,** Binary Sørensen–Dice dissimilarity between actual partners (coloured boxes and points) and design-matched non-partners (grey reference distributions), shown by tissue, treatment and experimental/origin stratum. The primary comparison includes 40 independent dyads, with five per treatment in each stratum. Lower dissimilarity indicates greater resemblance. Labels report matching-test p and BH-adjusted q values within the displayed strata; the pooled comparisons are shown in main Fig. 3A. **B,** Overall and tissue-specific Contact-minus-No Contact effects on absolute partner similarity (grey diamonds) and partner-specific convergence (blue circles). Both outcomes are oriented so that positive effects indicate greater similarity under Contact. Partner-specific convergence is the mean dissimilarity to design-matched non-partners minus dissimilarity to the actual partner. Points show estimates and horizontal bars show 95% dyad-bootstrap confidence intervals; the dashed line marks no effect. The random-pair reference was recalculated under each whole-dyad treatment reassignment. Tissue contrasts were BH-adjusted within each four-tissue outcome family. The intestinal absolute-distance effect is nominal (p = 0.034, q = 0.138). C–F, Lab comparisons involving one-female Contact, two-female Contact and one-female No Contact, with five independent tanks per condition. **C**, Tissue-specific partner convergence; two-female values are the mean of the two male–female comparisons within each tank. **D**, Overall differences in mean male–female convergence between two-female Contact and each one-female condition, with 95% confidence intervals. **E**, Thirteen behavioural comparisons between one- and two-female Contact tanks, based on session-averaged tank summaries; labels report exact permutation p values and q values adjusted across the 13 comparisons. Boxes in A, C and E show medians and interquartile ranges. **F**, Within-tank female–female convergence minus mean male–female convergence; positive values indicate greater female–female convergence. Coloured points represent tanks, and open symbols and error bars summarise the tissue-level estimates. Complete tests and interval definitions are provided in Supplementary Table S3 and the ESM S3 tables.

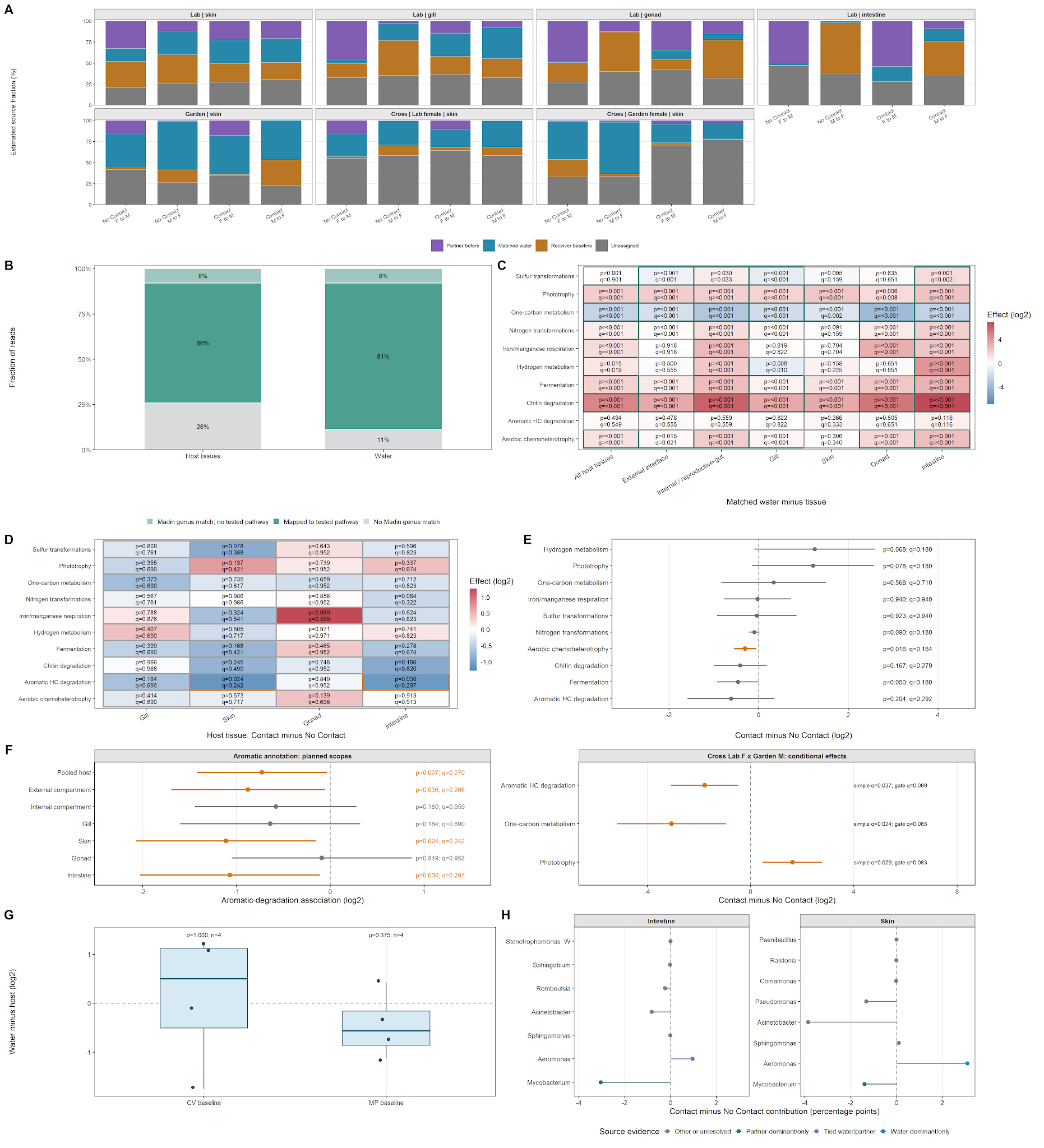

**Supplementary Figure S4. Source attribution and taxonomy-inferred functional profiles. A,** Mean FEAST fractions attributed to the partner before contact, tank water, the recipient baseline and unknown sources, shown by treatment, tissue and recipient direction. F to M denotes a male recipient with the female as partner source; M to F denotes the reverse. The analysis comprises 140 directional profiles from 40 independent dyads: 80 Lab profiles across four tissues, 20 Garden skin profiles and 40 Cross skin profiles. Lab baseline sources are design-matched proxies; Garden and Cross skin baselines are individual measurements. Unknown fractions are estimated by FEAST and are labelled ‘Unassigned’ in the plot. **B**, Read-weighted functional annotation coverage in 320 host-tissue profiles and 40 endpoint water samples, distinguishing reads mapped to tested functions, genus matches without a tested-function annotation and reads without a genus match. **C**, Water-minus-host functional contrasts for all tissues, external and internal compartments, and each tissue (30 comparison blocks per scope). Positive values indicate greater annotation abundance in water. Cross water and host profiles were pooled within replicate blocks because reciprocal direction could not be resolved from the water labels for this analysis. **D**, Within-tissue Contact-minus-No Contact functional contrasts across 40 tanks per tissue. Tile colours in C and D represent effects on the log2 scale; green borders indicate BH q < 0.05 and orange borders indicate nominal p < 0.05 without corrected support. Each tile reports p and q. **E**, Contact effects in water (40 tanks), with estimates and 95% confidence intervals. **F**, Aromatic-compound/hydrocarbon-degradation contrasts across the indicated anatomical scopes (left) and three conditional effects in the Lab-female × Garden-male Cross stratum (right). The conditional effects did not pass the Contact × stratum interaction gate and are exploratory. **G**, Descriptive baseline water-minus-host contrasts for aromatic-compound/hydrocarbon-degradation annotations, using four stratum-level summaries per state (CV and MP), rather than four independent tank-matched replicates. **H**, Descriptive genus contributions to the nominal intestinal and skin contrasts, expressed as Contact-minus-No Contact percentage-point differences. Colours distinguish partner-dominant, water-dominant, tied water/partner and other or unresolved source evidence; W denotes greater abundance in conventional-baseline water. These contributions are not an algebraic decomposition of the log-transformed model effect. Functional annotations represent inferred potential, not measured metabolic activity. Complete models, correction families and source definitions are provided in Supplementary Table S4 and the ESM S4 tables.

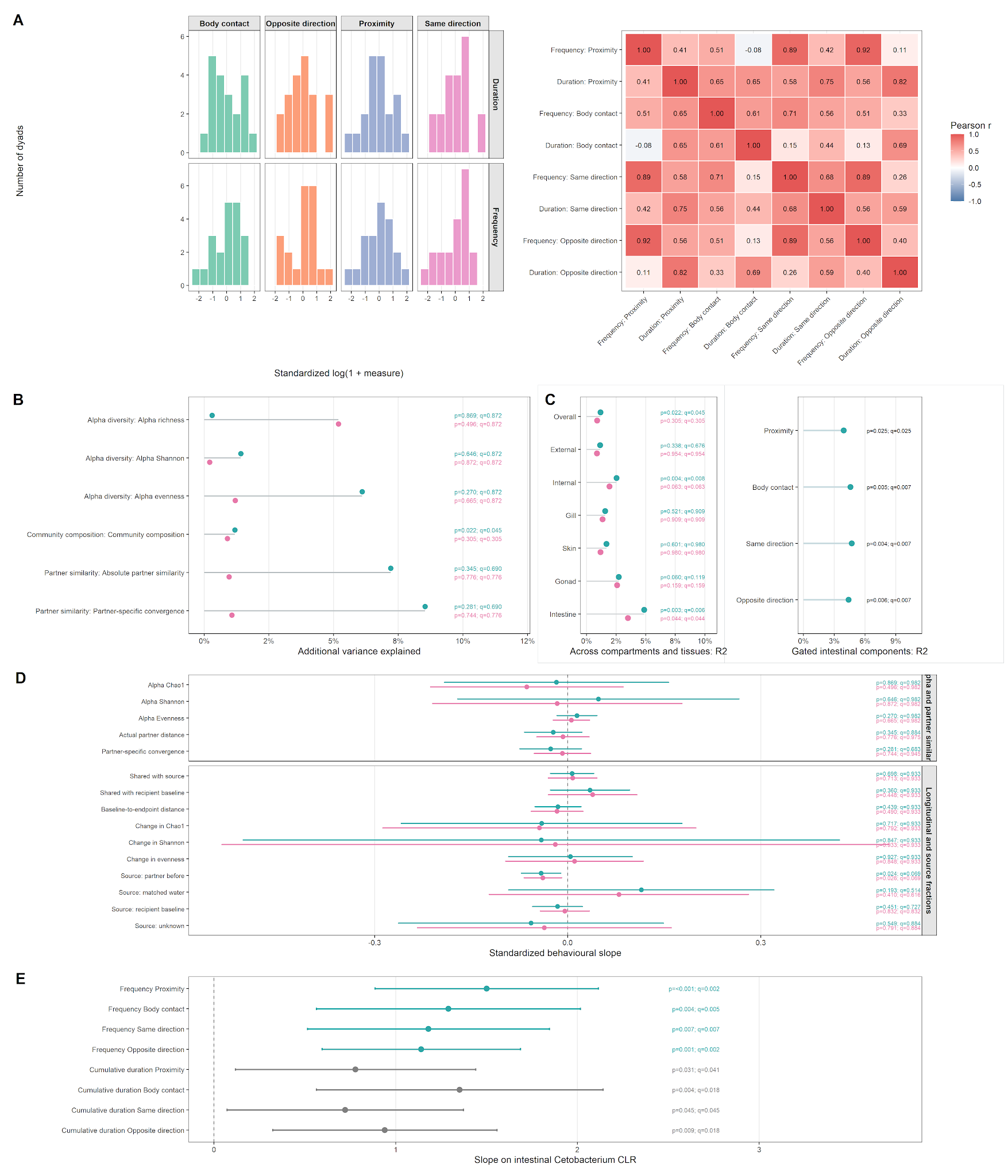

**Supplementary Figure S5. Behavioural measurements and associations with microbiome outcomes. A,** Distributions of standardised log(1 + measurement) values for the frequency and cumulative duration of four behaviours, and Pearson correlations among the eight components (20 Contact dyads). Same and opposite direction refer to side-by-side swimming. **B**, Additional variance explained by the interaction-frequency and interaction-duration indices beyond experimental/origin stratum for alpha diversity, community composition, absolute partner similarity and partner-specific convergence. Connecting lines link the two index estimates; they are not confidence intervals. **C**, Composition associations across compartments and tissues (left) and the four intestinal frequency-component tests following support for the aggregate frequency index (right). Duration follow-ups are also displayed but should be interpreted as sensitivity results because the overall duration association was unsupported. **D**, Stratum-adjusted behavioural slopes for diversity, partner similarity, longitudinal skin outcomes and FEAST source fractions. Primary endpoint analyses use 20 Contact dyads; the individual-baseline skin analyses use the 15 Garden/Cross Contact dyads. Positive slopes for actual partner distance indicate greater dissimilarity, whereas positive partner-specific convergence slopes indicate greater excess similarity to the actual partner. **E**, Associations of the eight behavioural components with intestinal *Cetobacterium* centred log-ratio (CLR) abundance in 20 Contact dyads, following the behaviour-first genus screen. Frequency and duration components form separate four-test correction families. Turquoise denotes frequency and pink denotes duration in B–D; in E, frequency is turquoise and cumulative duration is grey. Points and horizontal intervals in D and E show estimates and 95% confidence intervals; dashed lines mark zero. Labels report raw p and BH-adjusted q values under panel-specific families. B summarizes the prespecified aggregate-index tests, whereas D reports distinct endpoint and anatomical follow-up families; identical raw p values can therefore have different q values. The 290-test genus screen and the subsequent four-component *Cetobacterium* families are also separate. . Complete sample sets, models, correction families and sensitivity analyses are provided in the ESM S5 tables.

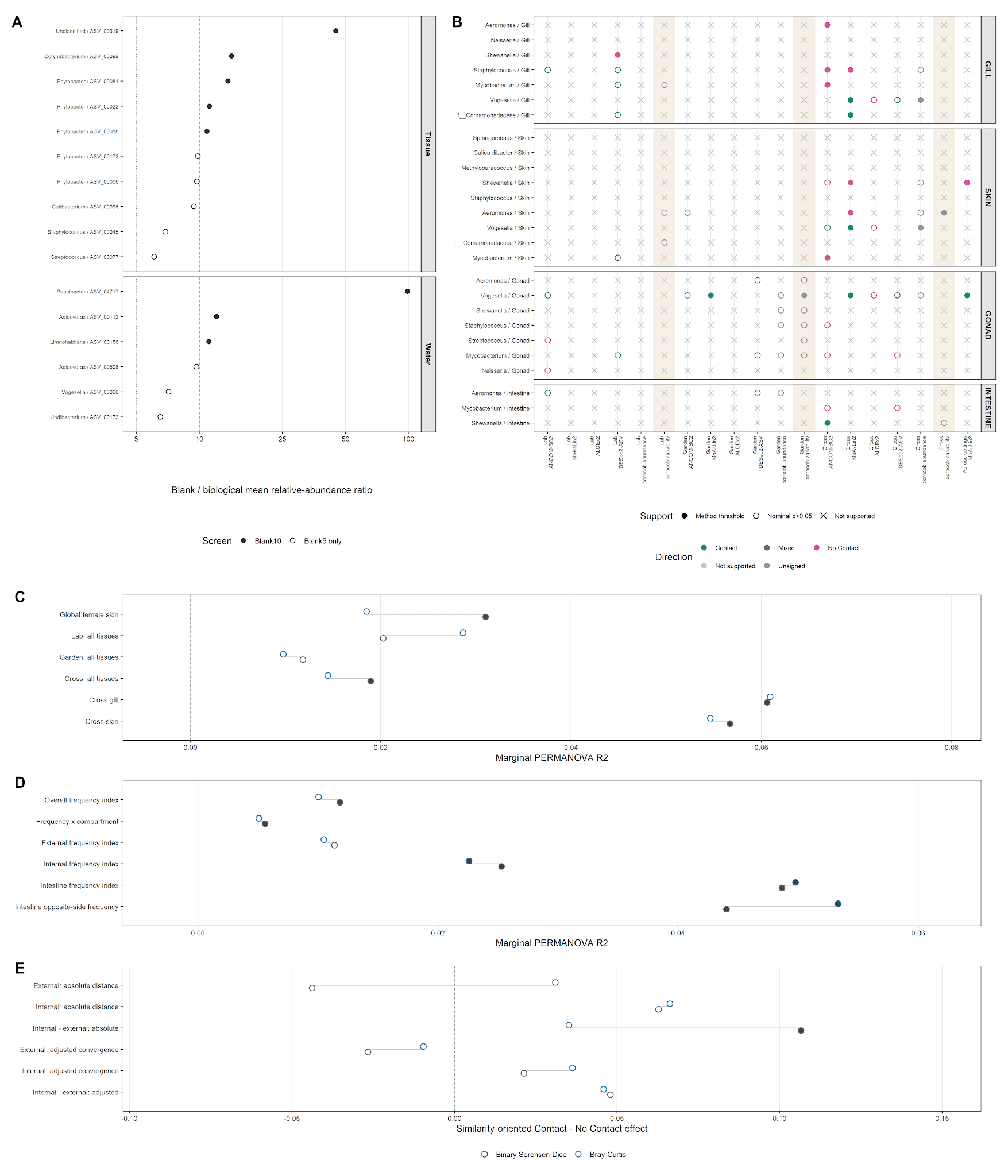

**Supplementary Figure S6. Blank controls, exploratory taxon screening and Bray–Curtis sensitivity analyses. A,** Ratios of mean relative abundance in extraction blanks to that in biological samples for 16 matrix-specific ASV flags: eight meeting the Blank10 criterion and eight additional Blank5-only flags. Filled and open symbols distinguish the two thresholds; tissue and water were screened separately. The abundance-ratio threshold was applied together with the prevalence criteria described in Methods. **B**, Exploratory Contact screening for 26 taxon–tissue combinations. Filled circles indicate support at the method-specific threshold, open circles indicate nominal p < 0.05 and crosses indicate no support. Colours indicate the direction of the association, where defined. Shaded corncob-variability columns concern between-fish heterogeneity rather than mean abundance; agreement among methods is not independent replication. C–E, Eighteen displayed comparisons between abundance-sensitive Bray–Curtis (blue) and primary binary Sørensen–Dice (grey): Contact effects on community composition (**C**), behavioural associations with composition (**D**), and Contact effects on absolute partner similarity and partner-specific convergence (**E**). Each connecting line joins estimates for the same contrast under the two metrics and is not a confidence interval. C and D show marginal PERMANOVA R²; E shows similarity-oriented Contact-minus-No Contact effects, for which positive values indicate greater similarity under Contact. The complete 58 matched results, support criteria, biological units, endpoint-specific sample sizes, tests and correction families are provided in the ESM S6 and BrayCurtis_sensitivity tables. Bray–Curtis analyses are secondary sensitivity checks.

**Supplementary Methods and statistical reporting**

**Statistical design and analysis hierarchy**

The independent unit was defined by the level at which each exposure was assigned. Specifically, Contact and No Contact treatments were assigned to tanks/dyads; therefore treatment labels were permuted and bootstrap samples were drawn as whole dyads within the four experimental/origin strata. Repeated tissues, the two fish in a dyad and repeated source-attribution directions were retained together. Longitudinal CV–MP labels were exchanged within individual females. PERMANOVA permutations preserved dyad, sex and tissue positions as required by each term. Mixed models included tank or dyad and, where relevant, fish nested within tank as random intercepts. Reduced-versus-full likelihood-ratio or permutation comparisons tested the added term of interest. Effect sizes, 95% confidence intervals, raw p values and BH-adjusted q values were retained together. The ESM model tables identify the analysed samples, fixed and random terms, restricted permutations, independent units and the correction family for each contrast reported in this study. PERMANOVA location tests were checked against group dispersion; the targeted mixed-model and design checks are collected in ESM_Table_S5_Model_checks.xlsx.

**Baseline and microbiome perturbation**

The analysis sequence kept the experimental phases separate. For Supplementary Fig. S1A,B, the baseline comparison used 80 conventional (CV) skin samples from both sexes, grouped by experimental setting and each fish’s own origin. Chao1 and Shannon were tested after sex adjustment by reduced-versus-full Freedman–Lane residual permutation (9,999 permutations); their group p values formed a two-endpoint BH family. Binary Sørensen–Dice composition was tested by marginal PERMANOVA for group and sex (9,999 permutations; BH across these two terms), with group dispersion checked separately by PERMDISP. A distinct baseline analysis of the 40 conventional females used their subsequent pairing strata; these females were the subjects of the CV–MP comparison. The all-sex alpha, composition and dispersion results and the distinct female-only baseline model are in ESM_S1_allsex_baseline_alpha_models.csv, ESM_S1_allsex_baseline_beta_models.csv, ESM_S1_allsex_baseline_dispersion.csv and ESM_S1_female_only_baseline_beta_model.csv.

The CV-versus-microbiome-perturbed (MP) comparison used 80 female skin observations (40 per phase): an individual random intercept for alpha diversity and constrained binary Sørensen–Dice permutations that respected repeated Garden and Cross females. Lab observations were independent. Baseline and perturbation tests used their declared, separate BH families. The female CV–MP model sequence and its setting-specific estimates are reported in ESM_Female_skin_global_model_hierarchy.csv and the corresponding all-tissue and dispersion checks are indexed in ESM Table S5 (model checks).

**Contact and No Contact models**

At the later social endpoint, 40 independent female skin samples (five Contact and five No Contact per stratum) entered nested alpha models for stratum, condition and interaction; binary Sørensen–Dice permutations shuffled condition labels within stratum. The social-endpoint family was corrected separately. These global models motivated the setting-specific analyses and did not combine CV/MP with Contact/No Contact as one intervention (Fig. 1D–F; Fig. 2C,D; Supplementary Fig. S1A,B and S2E; ESM model-hierarchy tables). The nested female-skin tests and their separate correction family are listed in ESM_Female_skin_global_model_hierarchy.csv.

For the all-sex social-endpoint analyses, we first estimated Contact alongside experimental/origin stratum, tissue and sex, then tested the prespecified setting and tissue interactions and their interpretable simple effects. Alpha models retained fish nested within the tank; binary Sørensen–Dice models retained both fish and all tissues within each whole-dyad permutation. Reciprocal Cross direction was modelled within Cross. Where both sexes were present, sex and Contact × sex were evaluated separately. Sterile-water exposure was fixed by sex at the social endpoint and could not be estimated as an independent covariate. Complete alpha formulas and tests are in ESM_Figure_02_alpha_model_hierarchy.csv and ESM_Figure_02B_sex_specific_Contact_tests.csv; the design-valid global, within-setting, female-condition and dispersion tests are in the ESM_Figure_S03 files and ESM_Table_S5_Model_checks.xlsx .

**Partner similarity and longitudinal change**

We analysed absolute partner dissimilarity separately from partner-specific convergence relative to matched non-partners. Within-condition tests against that reference and direct Contact–No Contact contrasts answer different questions. Direct contrasts permuted whole dyads within stratum, preserving both fish and tissues; the overall contrast preceded tissue and external-versus-internal follow-ups. The baseline-conditioned skin comparison used only Garden and Cross dyads with true individual prior samples. The model terms, independent units, correction families, intervals and unsupported tests are available in ESM_Figure_S03_convergence.xlsx and the ESM_Starting_partner_skin files.

For the female-only longitudinal skin sensitivity analyses, we used only Garden and reciprocal Cross females using a skin sample from the same individual before and after the social phase; Lab proxy baselines were excluded. For each dyad we counted ASVs detected at both times, before only and after only, and partitioned binary temporal dissimilarity into replacement and richness-difference components. Contact labels were permuted as whole dyads within each of the three strata (9,999 permutations). Models adjusted for stratum and the female baseline-to-endpoint read-depth relationship; endpoint diversity models also included the corresponding baseline diversity measure. Confidence intervals came from 1,500 stratified dyad bootstrap samples. BH correction was applied within the declared outcome families reported in the electronic supplementary material. Equal-depth and Blank10-stage count-table sensitivities assessed detection and filtering effects. Shared ASVs with the prior partner or matched endpoint water were treated as compatible detections, not evidence of a confirmed transmission route. The complete tests and diagnostics are in ESM_Longitudinal_female_skin.xlsx and the corresponding reproducible R script.

**Two-female extension design and tests**

The Lab social-complexity extension contained five independent tanks per treatment. The primary two-female microbiome response was the mean of both male–female dyads within tank, so the two females were not independent treatment replicates. Whole-group similarity, female–female convergence, pair-type-by-tissue mixed models and tank-level female–female minus mean male–female contrasts were secondary checks. Behaviour was averaged across three sessions per tank and compared by exact enumeration of 252 allocations of five tanks per group, with BH correction across 13 comparisons. Female identities could not be linked to individual microbiome profiles; focal summaries did not always identify the interaction partner; proximity was unavailable for the two-female condition; and the summary data could not estimate temporal partner switching. Complete estimates and unsupported tests are provided in Supplementary Fig. S3C–F and the ESM two-female tables.

**Source attribution and taxon evidence**

FEAST estimated whole-community source fractions from all eligible ASVs (Fig. 4 A, B). Sampled sources were the partner before cohabitation, matched tank water and the receiver's prior community or a design-matched proxy; the unknown fraction was estimated by FEAST, not sampled. Lab provided proxy baselines for four tissues, whereas Garden and Cross provided true individual baselines for skin. Source sets with different baseline availability were analysed separately. The main fit used the specified feature filter without matrix-specific Blank10 exclusions; a matched Blank10 sensitivity assessed those exclusions. The source-set and filtering details are in the main Methods and ESM_Figure_S04_Blank10_source_statistics.xlsx.

For the balanced Lab anatomical analysis, the two recipient directions were averaged within each of ten independent dyads. The four FEAST fractions were treated as one centred-log-ratio composition for tissue and compartment tests, with 9,999 within-dyad permutations (ESM_Figure_04A_Lab_Contact_Tissue_tests.csv). Each of six tissue pairs was also compared within the same ten dyads using exact two-sided sign-flip permutation (1,024 allocations), with BH adjustment across 24 source-by-tissue-pair tests. The all-skin source-fraction sensitivity in Supplementary Fig. S4A used 40 independent dyads from Lab, Garden and both reciprocal Cross directions. Its pooled Contact test permuted whole dyads within setting; within-setting tests enumerated 252 balanced allocations. Complete direction-averaged and direction-resolved results are in ESM_Figure_S04_Blank10_source_statistics.xlsx and the ESM_S04_bidirectional tables.

Targeted longitudinal-skin source-fraction comparison. To assess whether the estimated matched-water fraction exceeded the partner-prior fraction, we subtracted the latter from the former within each dyad after averaging its two skin sink directions. Only Garden and the two reciprocal Cross settings were eligible (10 independent dyads per setting). The FEAST source manifest confirmed true same-individual prior baselines and same-time matched tank water for all 60 associated sinks. Exact two-sided sign tests evaluated the count of positive dyad differences within setting; BH correction covered the three settings. Percentile intervals resampled dyads 20,000 times. This comparison concerns estimated source attribution; it neither propagates FEAST model uncertainty nor establishes microbial transmission direction. Full values are in the ESM Figure 4A post hoc workbook.

Matched Blank10 source sensitivity and same-ASV overlap. We reapplied the predeclared matrix-specific Blank10 exclusions separately to tissue and matched-water counts in the exact 140 source sets used for the directional FEAST analysis, while preserving samples, source labels and FEAST fitting settings. Lab retains CV/MP group proxy baselines for four organs; Garden and reciprocal Cross retain same-individual longitudinal baselines for skin. Contact was permuted as a whole-dyad label within each context. The two directions were first averaged per dyad for the original source-by-baseline-layer BH families; a separate paired-direction sensitivity tested Contact and Contact-by-direction in each context and source, correcting 28 comparisons within each term. Starting-distance models were refitted with the same covariates and model comparisons.

For the descriptive overlap panel, an ASV entered only when detected in both endpoint fish of the same dyad and tissue after Blank10. We then recorded presence of that same ASV in the eligible pre-contact partner, matched water and recipient baseline as one of eight patterns. Percentages use directional shared-ASV events as the denominator within context, Contact arm and direction; five dyads contribute to each row. This conditioning and the simultaneous water sampling mean the panel cannot estimate acquisition, exclusivity or transmission.

Using copies of the 140 original source sets, we removed matched water as a source and refitted FEAST with the same sink, fish sources, ASV counts, 1,000 EM iterations, seed and original per-set rarefaction depths. Comparisons were descriptive after averaging the two directions within each independent dyad; no new Contact significance tests were added. Removing a source forces FEAST to re-estimate and redistribute its fractions, so the RNA-only run is not an unbiased estimate of the true contribution of the omitted water. Exact paired values and reproducible inputs and scripts are in the ESM FEAST_DNA_RNA tables and the packaged sensitivity folder. The assay comparison is descriptive because tissue profiles used 16S rRNA-derived cDNA whereas tank water used 16S rDNA.

The source-context follow-up used longitudinal skin baselines where available in Garden and Cross. Longitudinal intestinal baselines were unavailable, so this assessed plausible reservoirs rather than direct intestinal source attribution.

**Taxon screening and source-context classification**

The Contact/No Contact taxon screen was exploratory and its methods did not have identical units or adjustment. Within settings, ANCOM-BC2 modelled treatment with estimable sex and, in Cross, origin terms; MaAsLin2 tests used treatment, sex and origin, adding experiment for its across-settings analysis. Neither model included a tank random effect. ALDEx2 used an unadjusted two-group comparison, DESeq2-ASV a treatment-only ASV model, and corncob abundance an adjusted mean model on a prevalence-ranked genus subset. Corncob variability instead tested the dispersion parameter to infer variability in taxa abundance . Only MaAsLin2 supplied an across-settings fit that is therefore reported in Figure S6B. Different response scales, filters and models prevent treating their calls as independent confirmations; the whole-tank, all-genus permutation check and its 602-test BH family are described in the main Methods and reported in the ESM.

The taxon-level source display considered 17 taxonomic labels nominated from Contact abundance, partner sharing or convergence, and behavioural evidence. After Blank10 filtering, 43 taxon–tissue rows had endpoint genus-sharing events, and 30 rows representing 13 genera had eligible matched pre-contact source sets. A directional event required at least one read assigned to the genus in both endpoint fish. The plotted event count is the number of eligible directional events, not independent dyads or transmitted ASVs. For each event, prior partner, matched-water and receiver-baseline detections were recorded separately. The ordered display rule can show one or two contexts even when additional contexts contain the genus; all source-detection proportions and rule thresholds remain in the ESM candidate-lineage table. These contexts are descriptive and are not taxon-specific FEAST fractions. Class assignment was made for each genus–tissue row after summarizing directional events, not independently for each event. The complete inclusion trail, decision rule and overlapping detections are in ESM_Figure_04C_candidate_lineage_README.md and its four companion CSV files. 'Unresolved' here is distinct from FEAST's model-estimated unknown fraction. The post-selection tank-level check covered all 30 source-eligible genus–tissue combinations. For gonadal *Vogesella*, the expanded-family q value was 0.722, and no test had q < 0.05. Thus the conditional result is a candidate-level sensitivity, not independent discovery evidence. Each tissue had two fish per tank across 40 Contact/No Contact tanks. Complete results and the 30-candidate reconciliation are in the ESM whole-tank tables.

**Taxonomy-inferred functional models**

Functional profiles were derived from the Blank10-filtered canonical ASV counts and analysed as taxonomy-inferred potential. The primary host analysis fitted each of ten prespecified functions to log2 relative abundance, with Contact, sex and tissue × experimental/origin stratum as fixed terms and fish nested within tank as random intercepts. Contact × tissue and Contact × stratum were tested in separate likelihood-ratio comparisons. Water had one sample per tank and was analysed separately; water-minus-host comparisons were descriptive across extraction matrices. BH correction covered the ten functions within each declared contrast family, with stratum-specific effects interpreted only after support for the interaction. Model diagnostics and the whole-tank sensitivity are in ESM_Functional_Contact_by_sex_diagnostics.csv, ESM_Functional_whole_tank_sensitivity.csv and ESM_Table_S5_Model_Checks.xlsx; complete tissue and water contrasts are in the ESM_S04 functional tables.

**Behavioural video tracking**

We recorded 20 Contact male–female dyads, five in each of Lab, Garden and the two reciprocal Cross directions, in 3.5-L Tecniplast tanks containing 1 L of sterile freshwater (1.5 PSU). Four Panasonic HC-V180 HD cameras (90× optical zoom) were positioned 50 cm above the tanks. Each dyad was filmed in three 20-min sessions at 0, 9 and 24 h of the social phase. The first minute of each recording was excluded from analysis, and opaque tank walls prevented visual contact and reflections between adjacent tanks. In EthoVision XT, the visible arena was calibrated to 18 × 10 cm; subject 1 was assigned to the male and subject 2 to the female. Session-level exports retained fish and session identifiers and provided event frequency, mean bout duration and cumulative duration for proximity, body contact, and side-by-side swimming in the same or opposite direction, together with velocity and distance moved. The four social behaviours, but not the locomotor measures, formed the prespecified frequency and duration indices. The five Lab tanks containing two MP females were analysed separately and did not contribute to the 20-dyad indices.

Behaviour and community assembly. The two predefined indices summarized interaction frequency and duration in 20 Contact dyads and were tested separately after adjustment for experimental/origin stratum. Scalar similarity and diversity outcomes contributed one observation per dyad. Community composition used binary Sørensen–Dice, retained tissue and sex positions, and permuted whole dyads within stratum. An aggregate association preceded compartment, tissue and individual-behaviour follow-ups; BH families followed that hierarchy. Baseline-adjusted skin convergence was restricted to the 15 Garden and Cross dyads with true longitudinal samples. Source-fraction checks used only eligible skin FEAST sets. The primary and gated tests, joint-index sensitivities, sample availability and diagnostics are in the ESM_Behaviour_assembly_sensitivity tables and the Figure 5/S5 statistical outputs. Behaviour was not measured in No Contact, so mediation or a Contact × behaviour interaction could not be estimated.

The intestinal Cetobacterium treatment control compared Contact and No Contact endpoint abundance with whole-dyad permutations and detection at the dyad level; it was separate from within-Contact behavioural regression.

**Additional sensitivity analyses**

Bray–Curtis sensitivity. We computed abundance-sensitive Bray–Curtis from the same canonical, unrarefied, Blank10-treated and minTotal10/minPrev2-filtered counts used for the corresponding binary Sørensen–Dice analyses. The sample sets, biological units, formulas, experimental strata, restricted permutations, behavioural gatekeeping and BH families were unchanged. We repeated only the defined Contact, tissue, behavioural and exploratory partner contrasts. Raw-count Bray–Curtis can reflect sequencing-depth variation as well as abundance differences, and an unsupported contrast does not establish equivalence. Supplementary Fig. S6C–E displays 18 representative matches; all 58 matched rows and model definitions are in the ESM BrayCurtis_sensitivity tables. For direct partner contrasts, the same-condition random-male reference was recalculated under every restricted whole-dyad treatment reassignment.

The analyses retained matrix-specific Blank10 filtering, a Blank5 sensitivity, rare-feature and rarefaction checks, dispersion diagnostics, source-baseline availability layers, starting-distance models, alternative behavioural transformations, locomotor-activity and sequencing-depth adjustment, leave-one-dyad-out checks and all-genus source-universe audits. Water and tissue were analysed with their appropriate extraction-matrix controls. These checks are indexed to Supplementary Figs. S1–S6 and their ESM files. Checks were chosen by model family: dispersion for PERMANOVA, residual and fit diagnostics for mixed models, and influence or restricted-permutation sensitivity at the tank/dyad level. Their available results are indexed in ESM Table S5 (model checks) and the corresponding ESM family tables.

**R software and packages**

Analyses were conducted in R. Core data handling and graphics used data.table, dplyr^1^, tidyr^2^, tibble, readr, stringr, ggplot2^3^, patchwork, scales and svglite. Community analyses used phyloseq, vegan and permute; linear and mixed models used stats, nlme^4^, lme4^5^, lmerTest^6^ and MASS^7^ where appropriate. Differential-abundance screening used ANCOM-BC2 (ANCOMBC)^8^, ALDEx2^9^, DESeq2^10^, MaAsLin2^11^ and corncob^12^. FEAST^13^ was used for source attribution. The active reconstruction environment used R 4.6.0; captured versions for the current reporting stack include vegan 2.7-5, permute 0.9-10, nlme 3.1-169, dplyr 1.2.1, tidyr 1.3.2, tibble 3.3.1, stringr 1.6.0, readr 2.2.0, ggplot2 4.0.3, patchwork 1.3.2, scales 1.4.0 and svglite 2.2.2. Exact availability and session metadata are supplied in the reproducibility archive; historical method-specific versions should be taken from the archived run logs rather than inferred from the current reconstruction library.

**Supplementary Results and interpretive detail**

**Baseline and microbiome perturbation**

Female-matched perturbation tests are the primary CV–MP comparison because only females were assigned to MP. In Lab, the across-tissue Chao1 term was unsupported (p = q = 0.147), but the skin-specific response survived false discovery rate (p = 0.009, q = 0.038). Binary Sørensen–Dice composition shifted across Lab tissues (R² = 0.074, q = 0.010), with a gill-specific effect (R² = 0.240, q = 0.023) and only a nominal skin signal (q = 0.099). The all-fish sex-adjusted sensitivity did not create a pooled Cross effect absent from the primary female comparison. Full model and dispersion tests appear in the ESM Figure S1/S2 tables.

**Contact, female skin and sex-specific follow-ups**

The four-stratum female-skin analyses used 40 independent Contact/No Contact endpoints. Stratum-adjusted Contact terms were supported for Chao1 richness (p = 0.0032, q = 0.0064), Shannon diversity (p = 0.00033, q = 0.0024) and evenness (p = 0.00061, q = 0.0024); Contact-by-stratum interactions were unsupported after correction. Binary Sørensen–Dice composition differed by Contact (R² = 0.031, p = 0.0019, q = 0.0051), while its Contact-by-stratum interaction was nominal (R² = 0.065, p = 0.040, q = 0.065; Fig. 2C,D; ESM_Female_skin_global_model_hierarchy.csv). In the design-stratified female-only tissue tests, Cross skin had lower Chao1, Shannon and evenness under Contact (q = 0.037, 0.016 and 0.016). Cross-gill evenness was supported (q = 0.048), whereas its Shannon contrast was nominal (p = 0.012, q = 0.059). Garden-intestine Chao1 and Shannon were higher under Contact (both q = 0.048). These female-recipient results complement, rather than replace, the all-sex tissue models (Supplementary Fig. S2E; ESM_Contact_female_alpha_exact_permutation_36_tests.csv).

In the all-sex alpha-diversity analysis, the skin Shannon contrast was statistically significant (q = 0.041), whereas the Contact × sex interaction was not; the female-skin result therefore does not establish a response exclusive to females. Within the Garden, the Contact effect across tissues was unsupported when considering both partners (Fig. S2, ESM). However, when considering only our female-recipient microbial profiles, Contact–No Contact differences were supported in skin and intestine within the four-tissue family (both q = 0.049), although the female across-tissue contrast was unsupported (q = 0.212; Supplementary Fig. S2C; ESM female-recipient beta tests).

In the longitudinal female-skin analysis, neither the number of ASVs lost nor the replacement component showed a supported Contact effect (ESM_Longitudinal_female_skin.xlsx).

For the corrected all-fish beta analysis, the Cross Contact-by-sex terms were supported in skin (R² = 0.023, p = 0.010, q = 0.040) and gonad (R² = 0.031, p = 0.023, q = 0.047). Follow-up Contact effects adjusting for reciprocal direction were observed in female skin (R² = 0.087, p = 0.0019, q = 0.0076), male skin (R² = 0.077, p = 0.0064, q = 0.0128) and female gonad (R² = 0.075, p = 0.0148, q = 0.0197), but not male gonad (p = 0.119). The four q values share one follow-up family. With whole-dyad treatment reallocations, none of the 12 primary fish-tissue dispersion checks passed BH correction; Garden gonad was nominal only. All effect sizes, raw p values, q values and sample counts are in the ESM Figure S3 design-valid tables.

The global female-skin Contact association was supported by binary Sørensen–Dice (R² = 0.031, q = 0.005), but not by the matched Bray–Curtis sensitivity (R² = 0.019, q = 0.348; Supplementary Fig. S6D; ESM BrayCurtis_sensitivity tables). No additional FDR-supported Contact effect emerged with Bray–Curtis.

**Partner similarity and source attribution**

For binary Sørensen–Dice, the Contact contrast in absolute partner distance differed between internal and external compartments (p = 0.0045, q = 0.027 across six compartment tests), although neither simple compartment contrast passed that adjustment. The corresponding interaction for random-pair-adjusted convergence was unsupported (p = 0.089). In the matched abundance-sensitive Bray–Curtis analysis, the absolute-distance interaction was also unsupported (p = q = 0.590). The anatomical absolute-distance pattern is therefore metric-dependent (Supplementary Fig. S3B and S6E; Supplementary Table S3; BrayCurtis_sensitivity tables).

The two-female extension showed no primary dose-like increase in mean male–female convergence. The secondary whole-group treatment-by-tissue interaction had p = 0.014, but the planned skin and gonad contrasts had q = 0.063. Female–female versus male–female pair-type and interaction tests were unsupported (p = 0.803 and 0.232). Behavioural one- versus two-female contrasts were unsupported after their 13-test correction (Supplementary Fig. S3C–F; ESM two-female tables).

**Source attribution and taxon evidence**

In the balanced Lab primary analysis, the four-part FEAST source mixture differed among tissues and compartments, with less estimated matched-water contribution internally (Fig. 4A,B). The direction-resolved source fractions in Lab, Garden and reciprocal Cross are shown in Supplementary Fig. S4A. Matrix-specific Blank10 source sensitivities retained the anatomical water pattern but did not support an overall Contact or Contact-by-direction effect after the declared source-family correction (ESM_Figure_S04_Blank10_source_statistics.xlsx). Shared endpoint ASVs often occurred in more than one eligible source set, so overlap alone does not establish their route of arrival (ESM_Figure_S04_Blank10_shared_ASV_events.csv).

**Taxonomy-inferred functional profiles**

The host functional mixed models had no convergence warnings, but normalized residuals for several zero-heavy groups were non-Gaussian. A design-stratified whole-tank permutation of equal tank means retained the negative direction for the aromatic/hydrocarbon group (p = 0.039, q = 0.391). None of ten Contact-by-sex extensions was supported (minimum raw p = 0.134; all BH q = 0.993). These sensitivities leave the main functional conclusion unchanged and limit parametric interpretation of nominal coefficients (ESM functional robustness table). The nominal reduction in taxa annotated for aromatic/hydrocarbon degradation did not pass correction across the functional family. The small CV baseline-water comparison did not clearly show enrichment of that annotation in water and cannot exclude a water-associated route. Taxonomy-inferred assignments are not measured metabolic activity (Supplementary Fig. S4C–H; ESM functional tables).

**Behavioural associations**

Among the 20 Contact dyads, interaction frequency was associated with intestinal community composition (Fig. 5; Supplementary Fig. S5). Neither interaction frequency nor duration showed a statistically supported link to partner similarity. In the 15 Garden and Cross dyads with skin samples from the same fish before and after the social phase, neither measure had a supported link to partner-specific convergence over time. We also found no supported link between either measure and the estimated partner or water source fractions in eligible skin samples (ESM_Behaviour_assembly_sensitivity tables).

The intestinal association with interaction frequency was supported by both binary Sørensen–Dice and Bray–Curtis. This association and the female-skin treatment contrast should not be interpreted as the same microbial response (Supplementary Fig. S6D,E; ESM BrayCurtis_sensitivity tables).

**Supplementary statistics and source data**

Separate machine-readable files accompany this document. They contain the complete panel statistics, p and q values, effect sizes, sample sizes, confidence intervals, permutation definitions, source-route tests and figure source data. Non-estimable and unsupported results remain included for transparency.

**Electronic supplementary material and computational reproducibility**

The electronic supplementary material is organized into 04_ESM_Tables, 05_Data_and_Code and selected main and supplementary figure folders. It includes the canonical phyloseq object, corrected sample metadata, behavioural records, analysis scripts, model and figure tables, package versions and checksums. ANALYSIS_CODE_OUTPUT_COVERAGE.csv links displayed analyses to their code, source data, statistics and figures. The reproduction README states the remaining independent clean-environment execution limitation.

Following the six-stage SORTEE^14^ computational-reproducibility framework, the present package records data and code provenance, correspondence between manuscript claims and archived outputs, executable analysis scripts, environment metadata and file checksums. Internal source-data checks and targeted figure/statistical reruns were completed.

1.	Wickham, H. *et al.* dplyr: A Grammar of Data Manipulation. (2023).

2.	Wickham, H. *et al.* tidyr: Tidy Messy Data. (2024).

3.	Kassambara, A. ggpubr: ‘ggplot2’ Based Publication Ready Plots. (2023).

4.	Pinheiro, J., Bates, D., & R Core Team. nlme: Linear and Nonlinear Mixed Effects Models. 3.1-172 https://doi.org/10.32614/CRAN.package.nlme (1999).

5.	Bates, D. *et al.* lme4: Linear Mixed-Effects Models using ‘Eigen’ and S4. (2026).

6.	Kuznetsova, A., Brockhoff, P. B. & Christensen, R. H. B. lmerTest Package: Tests in Linear Mixed Effects Models. *J. Stat. Softw.* **82**, 1–26 (2017).

7.	Ripley, B. *et al.* MASS: Support Functions and Datasets for Venables and Ripley’s MASS. (2026).

8.	Lin, H. & Peddada, S. D. Multigroup analysis of compositions of microbiomes with covariate adjustments and repeated measures. *Nat. Methods* **21**, 83–91 (2024).

9.	Explicit Scale Simulation for analysis of RNA-sequencing count data with ALDEx2 | NAR Genomics and Bioinformatics | Oxford Academic. https://academic.oup.com/nargab/article/7/3/lqaf108/8237892.

10.	Love, M. I., Huber, W. & Anders, S. Moderated estimation of fold change and dispersion for RNA-seq data with DESeq2. *Genome Biol.* **15**, 550 (2014).

11.	Mallick, H. *et al.* Multivariable association discovery in population-scale meta-omics studies. *PLOS Comput. Biol.* **17**, e1009442 (2021).

12.	Martin, B. D. *et al.* corncob: Count Regression for Correlated Observations with the Beta-Binomial. (2025).

13.	Shenhav, L. *et al.* FEAST: fast expectation-maximization for microbial source tracking. *Nat. Methods* **16**, 627–632 (2019).

14.	Pick, J. L. *et al.* The SORTEE guidelines for data and code quality control in ecology and evolutionary biology. *Peer Community J.* **6**, (2026).
